# A lung-brain pathway coordinates cardiorespiratory regulation and limits organ stress during exercise

**DOI:** 10.64898/2026.12.08.771580

**Authors:** Jie Li, Tiago A. Ferreira, Ransford A. Frimpong, Yin Liu

## Abstract

Sensory neurons innervating internal organs regulate diverse physiological processes to maintain homeostasis and protect the organs from stress and damage^1,2^. The respiratory and cardiovascular systems are anatomically and functionally connected, and the lungs and heart are both innervated by molecularly diverse sensory neurons in the vagal ganglia^3–5^. However, whether and how sensory input from one organ shapes the physiology of the other, and how these sensory pathways contribute to the coordinated cardiorespiratory functions across different physiological contexts, remain poorly understood. Here, we used organ-specific targeting strategies to activate pulmonary and cardiac *Npy2r^+^* sensory neurons and revealed a prominent role for the pulmonary population in coordinating respiratory and cardiovascular suppression, which can occur independently of one another. Pulmonary *Npy2r*^+^ neurons terminate predominantly at the alveolar epithelial-endothelial interface. Ablating these neurons left basal cardiorespiratory functions unchanged but increased respiratory motor output during exercise, delayed heart rate recovery afterward, and elevated exercise-induced stress responses in both organs. Together, these findings identify a lung-brain sensory pathway that shapes both respiratory and cardiovascular physiology, highlighting its role in cross-organ regulation beyond the lung itself. They also uncover a sensory feedback mechanism that counterbalances the drive to meet increased metabolic demands during exercise, constraining physiological adaptations within limits and protecting organs from excessive stress.

## Introduction

Interoceptive sensory pathways convey information about internal physiological states to the central nervous system to maintain homeostasis, initiate protective responses, and shape perception and emotion^1,2^. Sensory neurons residing in the vagal ganglia constitute a major interoceptive pathway. They innervate the majority of internal organs and regulate diverse physiological and behavioral functions, including regulating breathing patterns, blood pressure, and gastrointestinal motility, triggering protective reflexes such as coughing and vomiting, influencing feeding behavior, and shaping immune responses^6–8^. In the past decade, molecular profiling studies, initially using targeted gene panels and later with whole-transcriptomic analyses, have revealed extensive molecular diversity among vagal sensory neurons^3,4,9–13^, and substantial progress has been made in characterizing the anatomical features, sensory properties, and physiological functions of molecularly defined subpopulations of these neurons^5,9,11–17^. Linking the molecular and anatomical identities of vagal sensory neurons to their functional roles across different physiological contexts remains central to understanding the organizing principles of the interoceptive system.

One important question in the field is how the physiological functions of vagal sensory neurons are determined by their molecular identity and the organs they innervate. While sensory neurons monitor the physiological states of individual organs, the functions of internal organs are often tightly interconnected. Whether and how sensory inputs from one organ shape the physiology of other organs remains poorly understood. A challenge in addressing this question is that, despite being molecularly distinct at the whole transcriptomic level, vagal sensory neurons innervating different organs often share subtype-defining molecular markers. As a result, manipulating molecularly defined neuronal populations in the whole ganglia may affect neurons innervating multiple organs, making it difficult to attribute observed physiological changes to specific organ-innervating populations. Another fundamental question is how these neurons contribute to physiological regulation across different contexts. While some sensory pathways may continuously monitor and regulate organ functions under basal conditions, others may play more prominent roles when the body undergoes physiological challenges. In adapting to these challenges, the body must not only adjust organ functions to accommodate changing physiological needs but also prevent these adjustments from imposing excessive stress on the organs. How interoceptive sensory pathways contribute to the balance between physiological adaptation and organ protection remains largely unexplored.

These questions are particularly relevant to the lungs and heart, which are anatomically and physiologically tightly interconnected and both alter their functions across a wide range of physiological conditions. Both organs receive innervation from molecularly diverse populations of vagal sensory neurons^3–5,18^. One of the shared molecular subpopulations is marked by expression of the neuropeptide receptor *Npy2r*. *Npy2r*^+^ pulmonary and cardiac vagal sensory neurons are largely distinct populations, however, they share similar molecular profiles, such as expressing a high level of *Trpv1* and being largely negative for *Piezo2*^3,4,16^. Functional manipulation of *Npy2r*-lineage vagal sensory neurons has been shown to trigger changes in breathing and cardiovascular function, as well as a syncope-like response^9,16^. However, the respective contributions of pulmonary and cardiac *Npy2r*^+^ sensory neurons to these physiological responses remain unclear. Furthermore, whether the respiratory and cardiovascular responses are functionally interdependent, and under which physiological conditions these neurons contribute to cardiorespiratory regulation, remain unknown.

Here we selectively targeted and manipulated *Npy2r*^+^ vagal sensory neurons innervating the lungs and heart separately and revealed a prominent function of the lung-innervating population in triggering both respiratory and cardiovascular suppression through functionally separable mechanisms. In exploring the physiological contexts in which these neurons contribute to cardiorespiratory regulation, we uncovered an unexpected role for pulmonary *Npy2r*^+^ neurons in limiting respiratory motor output during exercise, facilitating heart rate recovery afterward, and attenuating exercise-associated cardiopulmonary stress responses.

## Results

### Organ-specific targeting of *Npy2r*^+^ vagal sensory neurons innervating the lungs and heart

To selectively target lung- or heart-innervating *Npy2r*^+^ vagal sensory neurons, we delivered Cre-dependent AAV-retro viruses directly into the lungs or heart of adult *Npy2r*^ires-Cre/+^ mice^9^. Viruses were administered by intratracheal instillation for the lungs and direct injection into the ventricular myocardium for the heart (Extended Data Fig. 1a). Consistent with previous findings, dual-color retrograde labeling from the two organs revealed largely non-overlapping populations of vagal sensory neurons^16^ (Extended Data Fig. 1b, c). To further assess the organ specificity of these targeting strategies, we expressed alkaline phosphatase in either population and visualized their axons using whole-mount staining and clearing. Following intratracheal viral delivery, we detected no labeled axons in the heart. Conversely, following myocardial injection, the vast majority of lung lobes showed no labeled axons, with 1-2 axons occasionally detected (2 of 20 lobes from four mice), potentially reflecting viral spread through the circulation (Extended Data Fig. 1d). Together, these results confirm previous findings that the lung and heart are innervated by largely distinct populations of *Npy2r*^+^ vagal sensory neurons and demonstrate that our viral delivery strategies enable highly organ-specific genetic targeting, particularly for lung-innervating neurons.

### Pulmonary *Npy2r*^+^ sensory neurons drive coordinated cardiorespiratory suppression

Using these organ-specific targeting strategies, we next investigated how lung- and heart-innervating *Npy2r*^+^ vagal sensory neurons (hereafter referred to as pulmonary and cardiac *Npy2r*^+^ sensory neurons, PSN*^Npy2r^* and CSN*^Npy2r^*, respectively) regulate respiratory and cardiovascular functions through optogenetic activation. Intratracheal instillation of AAV-retro-Syn-DIO-ChrimsonR-tdTomato resulted in approximately 100 neurons expressing ChrimsonR-tdTomato in each vagal ganglion (109 ± 13 on the left and 107 ± 24 on the right) (Fig. 1a-c). We also examined the peripheral axonal projections and terminals of the targeted population in the lungs. Whole-mount staining of lung lobes showed the majority of the labeled axons projecting along the conducting airways, with a small fraction projecting along the pulmonary vasculature (Extended Data Fig. 1e-g). Virtually all axons projecting along the conducting airways did not terminate in the conducting airway and instead formed elaborate terminal branches shortly after leaving the conducting airways. High-resolution confocal imaging of the terminals revealed that the alveolar terminals resided in the interstitial space between capillary endothelial cells and type I alveolar epithelial cells (Fig. 1d). The terminal locations of PSN*^Npy2r^* suggest that the majority of them monitor internal signals at the alveoli-capillary interface (Fig. 1e).

**Fig. 1.**
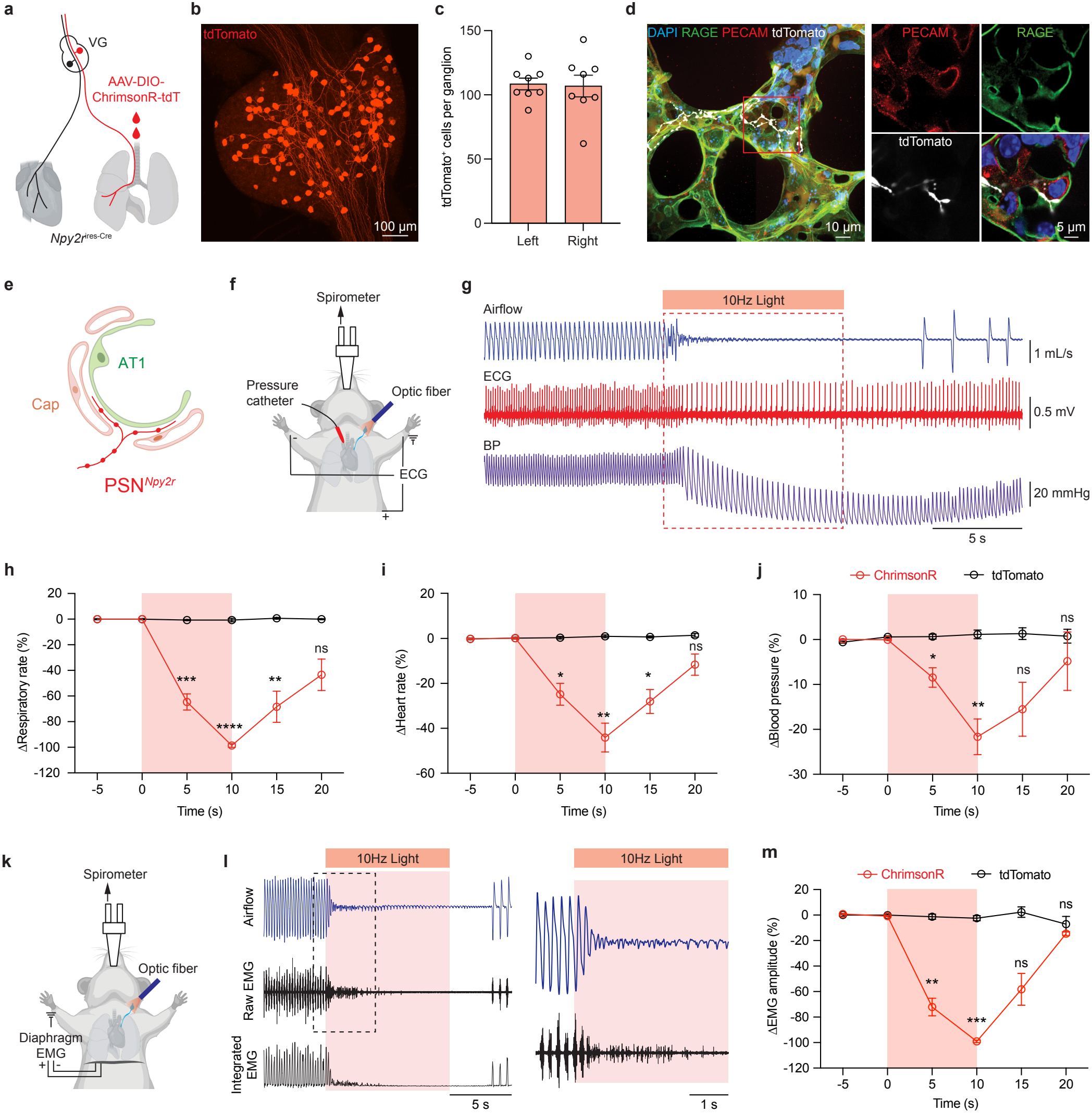
PSN*^Npy2r^*activation triggers simultaneous cardiorespiratory suppression. (a) Schematic illustrating organ-specific targeting of PSN*^Npy2r^* via intratracheal instillation of AAV-DIO-ChrimsonR-tdTomato in *Npy2r*^ires-Cre^ mice. (b) Representative image (maximum-intensity projection) of a vagal ganglion showing tdTomato labeled PSN*^Npy2r^*. (c) Quantification of tdTomato⁺ PSN*^Npy2r^*. Each dot represents one ganglion. (d) Representative confocal images showing tdTomato⁺ sensory terminals in the alveolar interstitium between capillary endothelial cells and alveolar type I epithelial cells. (e) Schematic of the anatomical localization of PSN*^Npy2r^* terminals. (f) Schematic illustrating simultaneous recordings of respiratory airflow, electrocardiogram (ECG), and blood pressure (BP) during optogenetic activation of PSN*^Npy2r^*. (g) Representative traces of airflow, ECG, and BP during optogenetic activation of PSN*^Npy2r^*. (h-j) Quantification of changes in respiratory rate (h), heart rate (i), and BP (j) during and after optogenetic activation of PSN*^Npy2r^* normalized to the mean values during 10 s prior to photostimulation (n = 7 ChrimsonR and 8 tdTomato mice). Each point represents the mean value during the 5 s prior to the indicated time point. Two-way ANOVA with Geisser–Greenhouse correction, followed by Šídák’s multiple comparisons test. All comparisons were made between ChrimsonR and tdTomato mice at the corresponding time points. (h) At 5 s, ***P = 0.0003; at 10 s, ****P < 0.0001; at 15 s, **P = 0.0078; at 20 s, P = 0.0715. (i) At 5 s, *P = 0.0117; at 10 s, **P = 0.0023; at 15 s, *P = 0.0101; at 20 s, P = 0.1849. (j) At 5 s, *P = 0.0304; at 10 s, **P = 0.0057; at 15 s, P = 0.1719; at 20 s, P = 0.9671. (k) Schematic illustrating simultaneous recordings of respiratory airflow and diaphragm electromyography (EMG) during optogenetic activation of PSN*^Npy2r^*. (l) Representative simultaneous recordings of airflow and diaphragm EMG during optogenetic activation of PSN*^Npy2r^*, showing that PSN*^Npy2r^* activation suppresses breathing by inhibiting diaphragm muscle activity. (m) Quantification of changes in diaphragm EMG amplitude during and after optogenetic activation of PSN*^Npy2r^* normalized to the mean values during 10 s prior to photostimulation (n = 4 ChrimsonR and 3 tdTomato mice). Each point represents the mean value during the 5 s prior to the indicated time point. Two-way ANOVA with Geisser–Greenhouse correction, followed by Šídák’s multiple comparisons test. All comparisons were made between ChrimsonR and tdTomato mice at the corresponding time points. At 5 s, **P = 0.0069; at 10 s, ***P = 0.0003; at 15 s, P = 0.0748; at 20 s, P = 0.9254.

To assess the physiological functions of PSN*^Npy2r^*, we delivered light through an optical cannula positioned directly above the vagal ganglia of urethane-anesthetized mice while simultaneously monitoring respiratory airflow, heart rate, and arterial blood pressure using spirometry, electrocardiography (ECG), and a pressure catheter inserted into the carotid artery (Fig. 1f). Photostimulation (10 Hz, 5 ms pulses for 10 s) induced a complete cessation of respiratory airflow at the expiratory phase (apnea), accompanied by marked decreases in heart rate (bradycardia) and blood pressure (hypotension) (Fig. 1g-j). Both the respiratory and cardiovascular suppression persisted beyond the stimulation period, suggesting that brief activation of these neurons can trigger sustained physiological responses rather than transient reflexes that closely track the stimulus.

The cessation of respiratory airflow could result from either suppression of respiratory muscle activity or airway obstruction despite preserved respiratory effort. To distinguish between these possibilities, we simultaneously recorded respiratory airflow and diaphragm electromyographic (EMG) activity during optogenetic activation of PSN*^Npy2r^* (Fig. 1k and Extended Data Fig. 2). Photostimulation markedly suppressed diaphragm EMG activity, coinciding with the cessation of respiratory airflow (Fig. 1l, m). Therefore, the observed apnea is due to a strong suppression of respiratory motor output.

Together, these results show that activation of PSN*^Npy2r^* induces profound suppression of both the respiratory and cardiovascular functions, raising the question of whether CSN*^Npy2r^* can evoke similar effect.

### CSN*^Npy2r^* does not induce a comparable cardiorespiratory suppression

To determine the cardiorespiratory responses to activation of CSN*^Npy2r^*, we injected the same virus into the ventricular myocardium and performed photostimulation under identical experimental conditions. Although on average 75 neurons expressed ChrimsonR following myocardial injection (73 ± 18 on the left and 77 ± 24 on the right; Extended Data Fig. 3a-c), photostimulation of CSN*^Npy2r^* produced minimal, if any, changes in breathing patterns, heart rate, or blood pressure (Extended Data Fig. 3d-g). To determine whether cardiac vagal sensory neurons could elicit physiological responses under these experimental conditions, we next expressed ChrimsonR in a broader population of cardiac sensory neurons without restricting targeting to *Npy2r*^+^ neurons (referred to as pan-CSN). These experiments were also performed in *Npy2r*^ires-Cre/+^ mice to maintain consistency in genotype and genetic background across experimental groups (Extended Data Fig. 3i). This strategy targeted approximately 200 neurons in each ganglion (208 ± 44 on the left and 223 ± 50 on the right, Extended Data Fig. 3j, k), and photostimulation induced a modest but significant decrease in blood pressure without detectable bradycardia or respiratory suppression (Extended Data Fig. 3l-o). These results demonstrate that optogenetic activation of cardiac vagal sensory neurons can elicit autonomic responses, but activation of CSN*^Npy2r^* does not reproduce the profound cardiorespiratory suppression induced by PSN*^Npy2r^*.

The different physiological responses triggered by PSN*^Npy2r^* and CSN*^Npy2r^* raise the possibility that they engage different downstream pathways in the brainstem. We therefore examined the central projections of these two populations. Both PSN*^Npy2r^* and CSN*^Npy2r^* project to the caudal nucleus of the solitary tract (NTS) and area postrema (AP) (Extended Data Fig. 3h and Extended Data Fig. 4), and unilateral ganglion labeling revealed that they both terminate bilaterally in the region (Extended Data Fig. 5). However, their terminal densities differed between these two regions: PSN*^Npy2r^* exhibited a higher density of terminals in the NTS, whereas CSN*^Npy2r^* projected more densely to the AP. These differences in central projection patterns suggest that neurons in the NTS potentially mediate the cardiorespiratory suppression induced by PSN*^Npy2r^* activation.

### Respiratory and cardiovascular responses induced by PSN*^Npy2r^* activation are independent of each other

The cardiovascular and respiratory systems are functionally interconnected. We therefore examined whether the responses triggered by PSN*^Npy2r^* activation in these two systems are interdependent. Because bradycardia and hypotension may result from increased parasympathetic activity, we administered glycopyrrolate, a muscarinic acetylcholine receptor antagonist that does not readily cross the blood-brain barrier, prior to photostimulation. Glycopyrrolate largely abolished the cardiovascular responses induced by PSN*^Npy2r^* activation (Fig. 2a-c), whereas the apnea response remained unaffected (Fig. 2d). We next corrected apnea-induced ventilation deficit by mechanically ventilating the mice. While mechanical ventilation (150 breaths/min, 13 cmH2O target pressure) maintained the breathing cycles (Fig. 2e, f), photostimulation of PSN*^Npy2r^* still induced a comparable level of bradycardia and hypotension as observed in non-ventilated mice (Fig. 2g, h). Together, these results show that respiratory and cardiovascular suppression induced by PSN*^Npy2r^* activation can occur independently of each other, suggesting that these responses are potentially mediated by separate downstream neural pathways.

**Fig. 2.**
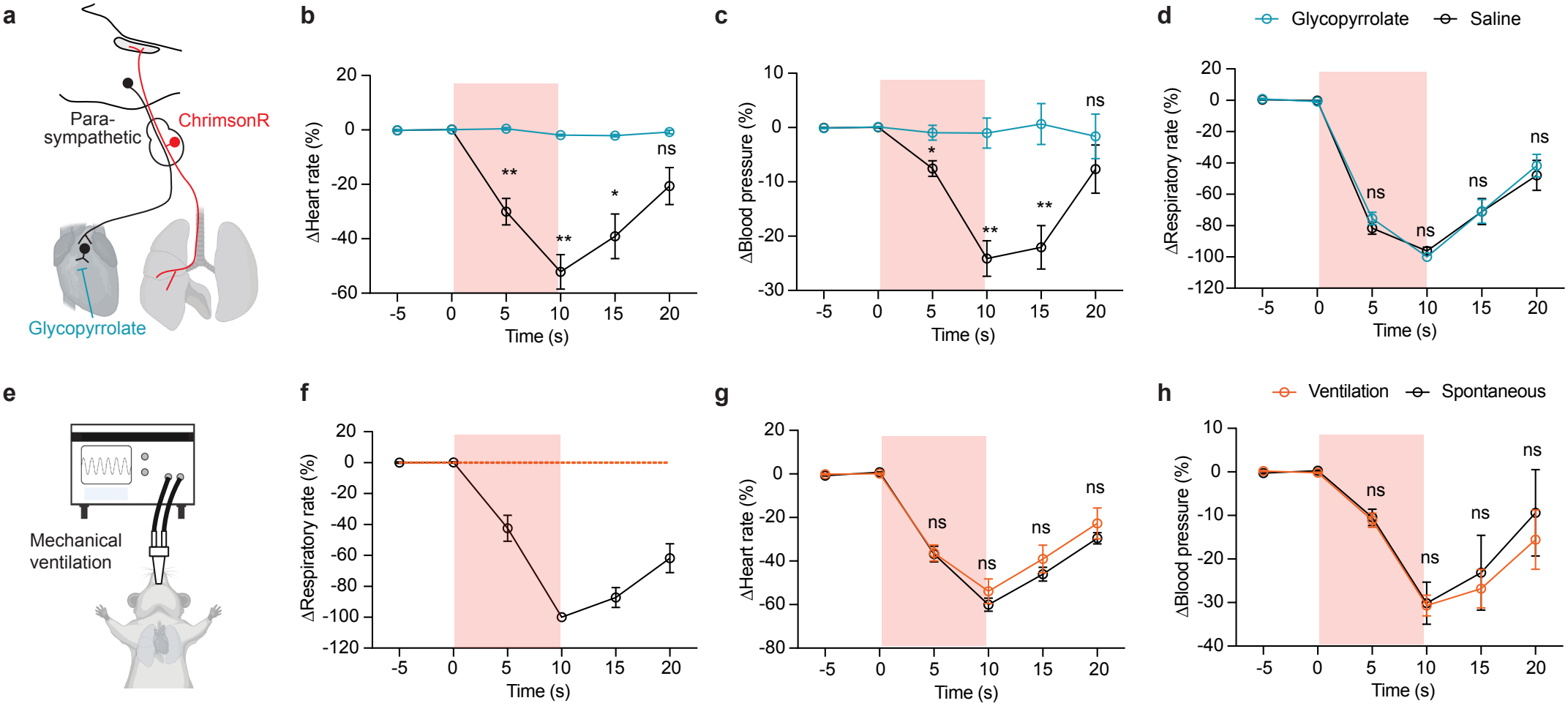
Respiratory and cardiovascular responses induced by PSN*^Npy2r^* activation are independent of each other. (a) Schematic illustrating the peripheral blockade of parasympathetic signaling by glycopyrrolate during optogenetic stimulation of PSN*^Npy2r^*. (b-d) Quantification of changes in heart rate (b), BP (c), and respiratory rate (d) during and after optogenetic stimulation of PSN*^Npy2r^* in saline- and glycopyrrolate-treated mice (n = 7 mice per group). Glycopyrrolate markedly attenuated the optogenetic activation-induced decreases in heart rate and blood pressure while leaving respiratory suppression largely unaffected. Two-way ANOVA with Geisser–Greenhouse correction, followed by Šídák’s multiple comparisons test. (b) At 5 s, **P = 0.0047; 10 s, **P = 0.0013; 15 s, *P = 0.0240; 20 s, P = 0.1501. (c) At 5 s, *P = 0.0342; 10 s, **P = 0.0011; 15 s, **P = 0.0084; 20 s, P = 0.9166. (d) At 5 s, P = 0.8834; 10 s, P = 0.7069; 15 s, P > 0.9999; 20 s, P = 0.9970. (e) Schematic illustrating mechanical ventilation during optogenetic stimulation of PSN*^Npy2r^* to maintain ventilation independently of spontaneous respiratory activity. (f-h) Quantification of changes in respiratory rate (f), heart rate (g), and blood pressure (h) during and after optogenetic stimulation of PSN*^Npy2r^* under mechanical ventilation or spontaneous breathing (n = 7 mice per group). Respiratory rate was maintained at a constant level by mechanical ventilation, whereas optogenetic stimulation suppressed respiratory rate during spontaneous breathing (f). Bradycardia and hypotension induced by optogenetic activation of PSN*^Npy2r^* persisted despite mechanical ventilation (g, h). Heart rate and blood pressure were analyzed by two-way ANOVA with Geisser–Greenhouse correction, followed by Šídák’s multiple comparisons test. (g) At 5 s, P > 0.9999; 10 s, P = 0.9348; 15 s, P = 0.9261; 20 s, P = 0.9517. (h) At 5 s, P > 0.9999; 10 s, P > 0.9999; 15 s, P = 0.9994; 20 s, P = 0.9970.

### PSN*^Npy2r^* activation induces cardiorespiratory suppression and alters behavior in unanesthetized mice

We next asked whether PSN*^Npy2r^* triggers the same physiological responses in unanesthetized mice. To activate these neurons in unanesthetized mice, we delivered light to their central projections through an optical cannula positioned over the NTS (Fig. 3a, b). Because these neurons project bilaterally to the NTS, positioning the cannula on one side of NTS can stimulate axons from both ganglia. We monitored breathing patterns using whole-body plethysmography (WBP) and heart rate using an implanted ECG telemetry device. Upon photostimulation, we observed similar cardiorespiratory responses to those seen in anesthetized mice, including prolonged apnea and severe bradycardia. Glycopyrrolate abolished the induced bradycardia but did not attenuate, and even prolonged, the induced apnea (Fig. 3c-f). These results demonstrate that the cardiorespiratory suppression observed under urethane anesthesia can also be elicited in unanesthetized mice.

**Fig. 3.**
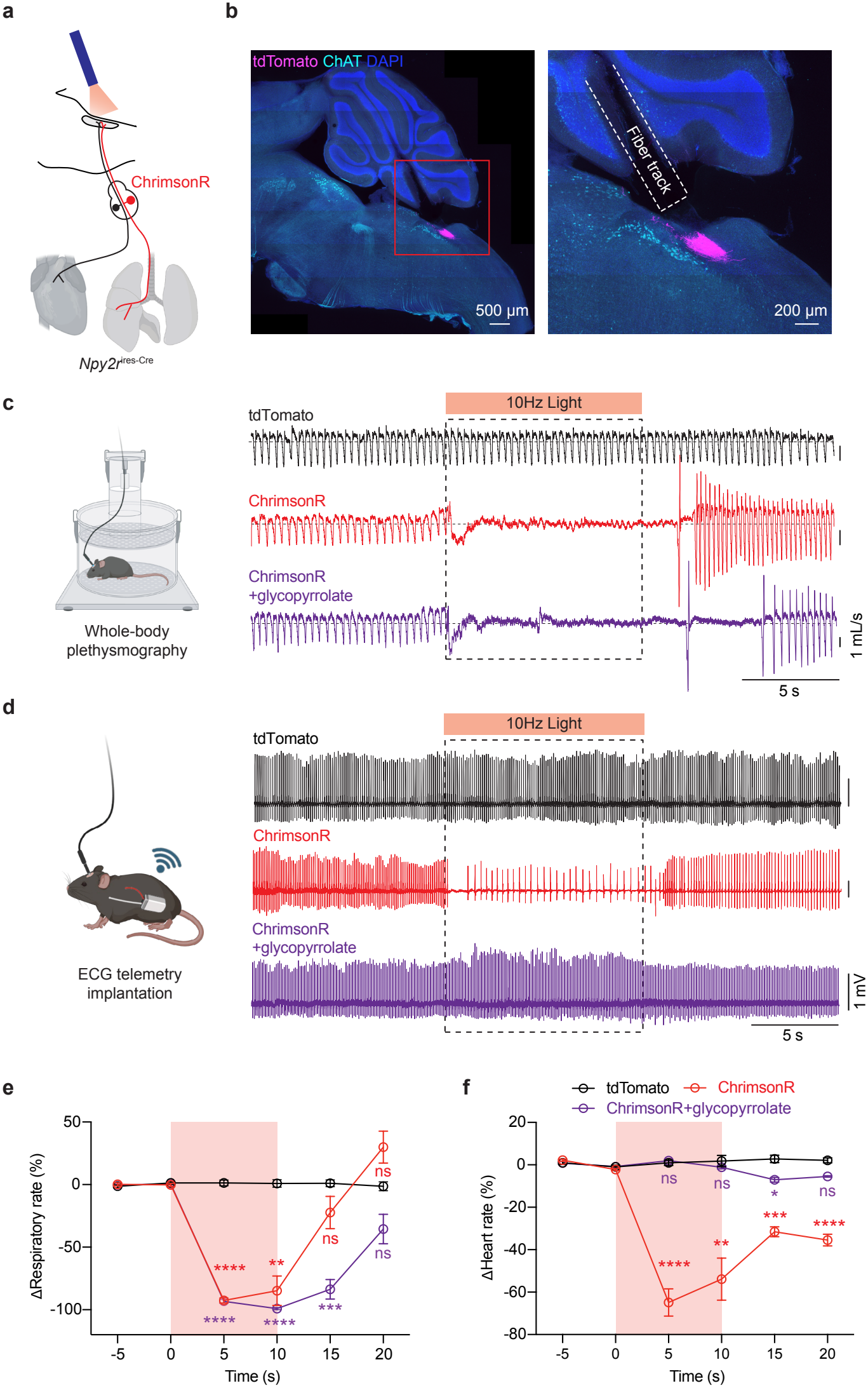
PSN*^Npy2r^* activation induces cardiorespiratory suppression in unanesthetized mice. (a) Schematic illustrating optogenetic stimulation of PSN*^Npy2r^* central projections via an optical fiber cannula implanted above the NTS. (b) Representative images of a sagittal brainstem section showing the cannula placement above the PSN*^Npy2r^* central terminals in the NTS. (c, d) Optogenetic activation of PSN*^Npy2r^* induced respiratory and cardiac suppression in unanesthetized mice. Left, schematics illustrating whole-body plethysmography (WBP; c) and wireless ECG telemetry (d) recordings combined with optogenetic stimulation. Right, representative airflow (c) and ECG (d) traces from three groups of mice: tdTomato, ChrimsonR, and ChrimsonR-expressing mice with glycopyrrolate administration. Glycopyrrolate largely abolished stimulation-induced bradycardia while respiratory suppression persisted. (e, f) Quantification of changes in respiratory rate (e; n = 8 ChrimsonR, 7 tdTomato, and 7 ChrimsonR + glycopyrrolate mice) and heart rate (f; n = 6 ChrimsonR, 5 tdTomato, and 4 ChrimsonR + glycopyrrolate mice) during and after optogenetic stimulation of PSN*^Npy2r^* in unanesthetized mice. Two-way ANOVA with Geisser–Greenhouse correction, followed by Šídák’s multiple comparisons test. All statistical comparisons were made against tdTomato controls at the corresponding time points. (e) At 5 s: ChrimsonR vs. tdTomato, ****P < 0.0001; tdTomato vs. ChrimsonR + glycopyrrolate, ****P < 0.0001. At 10 s: ChrimsonR vs. tdTomato, **P = 0.0021; tdTomato vs. ChrimsonR + glycopyrrolate, ****P < 0.0001. At 15 s: ChrimsonR vs. tdTomato, P = 0.8933; tdTomato vs. ChrimsonR + glycopyrrolate, ***P = 0.0002. At 20 s: ChrimsonR vs. tdTomato, P = 0.5599; tdTomato vs. ChrimsonR + glycopyrrolate, P = 0.4060. (f) At 5 s: ChrimsonR vs. tdTomato, ****P < 0.0001; tdTomato vs. ChrimsonR + glycopyrrolate, P > 0.9999. At 10 s: ChrimsonR vs. tdTomato, **P = 0.0036; tdTomato vs. ChrimsonR + glycopyrrolate, P = 0.9882. At 15 s: ChrimsonR vs. tdTomato, ***P = 0.0009; tdTomato vs. ChrimsonR + glycopyrrolate, *P = 0.0171. At 20 s: ChrimsonR vs. tdTomato, ****P < 0.0001; tdTomato vs. ChrimsonR + glycopyrrolate, P = 0.1837.

During those physiological recording experiments, we observed that the animals exhibited changes in locomotion. To better quantify these changes, we performed open-field test and found that PSN*^Npy2r^* activation dramatically reduced locomotor activity, as the distance traveled shortly after photostimulation was significantly reduced (Extended Data Fig. 6). This behavioral effect persisted following glycopyrrolate administration, suggesting that this effect was not simply secondary to the cardiovascular suppression induced by PSN*^Npy2r^* activation.

### PSN*^Npy2r^* regulates respiratory motor output during exercise and heart rate recovery afterward

Given the robust physiological responses induced by PSN*^Npy2r^* activation, we next sought to determine under which physiological conditions these neurons contribute to cardiorespiratory regulation by selectively ablating them. To achieve this, we bilaterally injected an AAV expressing Flp recombinase-dependent diphtheria toxin subunit A (DTA; AAV9-Syn-fDIO-DTA) into the vagal ganglia of *Npy2r*^ires-Cre/+^ mice and delivered Cre-dependent Flp AAV (AAV-retro-Syn-DIO-Flp) into the lungs by intratracheal instillation (Fig. 4a). To validate the efficiency of this strategy, we crossed *Npy2r*^ires-Cre/+^ mice with the Ai65 (RCFL-tdT) reporter line, a Cre and Flp dual recombinase-dependent reporter line, and combined intratracheal delivery of AAV-retro-Syn-DIO-Flp with unilateral injection of AAV9-Syn-fDIO-DTA into the vagal ganglion (Extended Data Fig. 7a). Compared with the contralateral ganglion, which contained approximately 150 tdTomato^+^ neurons, the DTA-injected ganglion contained very few tdTomato^+^ neurons (Extended Data Fig. 7b, c), indicating high ablation efficiency.

**Fig. 4.**
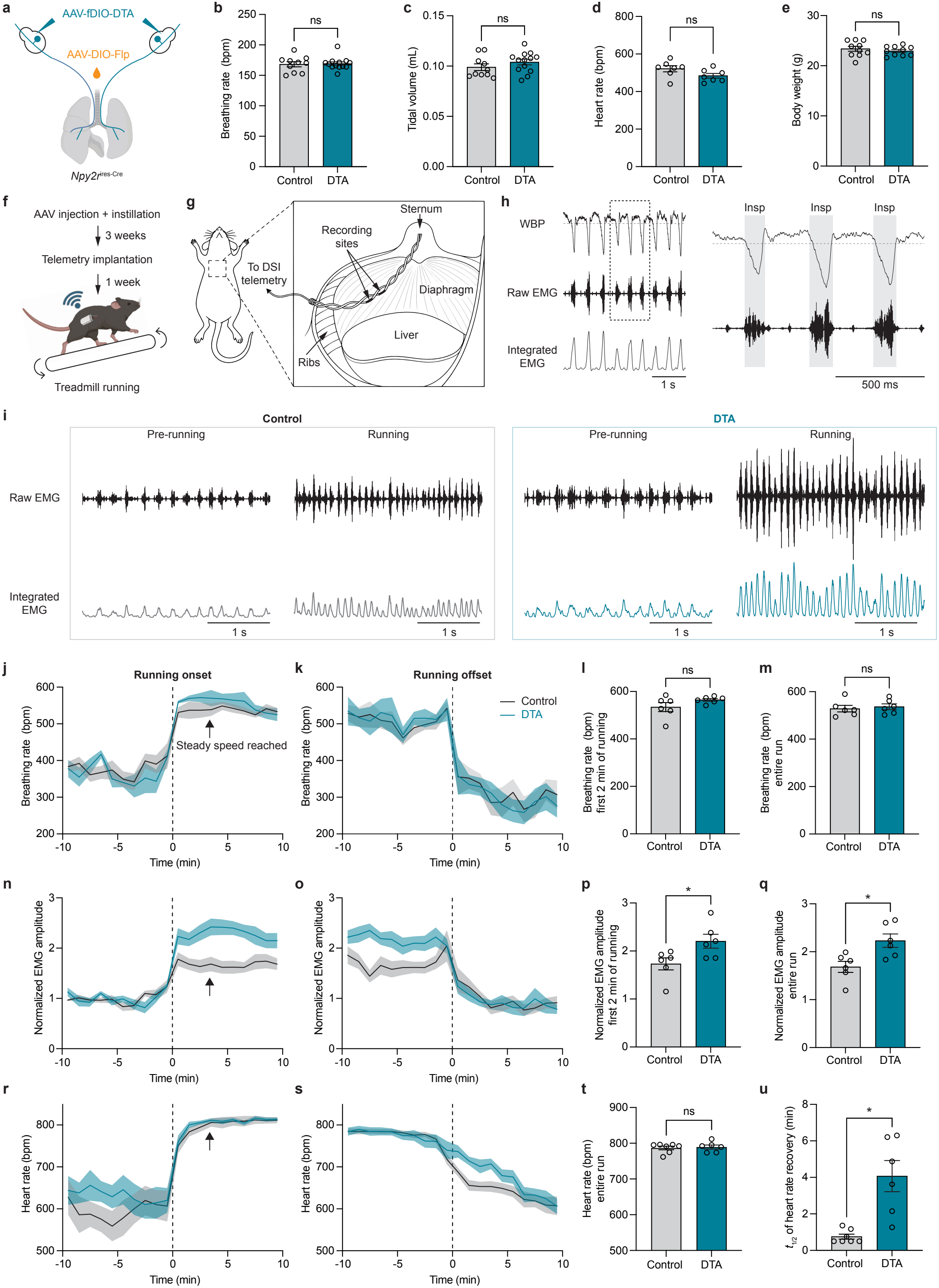
PSN*^Npy2r^* regulates respiratory motor output during exercise and heart rate recovery. (a) Schematic illustrating selective bilateral ablation of PSN*^Npy2r^* through an intersectional viral-genetic strategy, sparing *Npy2r⁺* vagal sensory neurons innervating other organs. Bilateral vagal ganglion injection of AAV-fDIO-DTA was combined with intratracheal instillation of AAV-DIO-Flp in *Npy2r^ires-Cre^* mice. (b-e) Quantification of baseline respiratory rate (b; n = 10 control and 13 DTA mice), tidal volume (c; n = 10 control and 13 DTA mice), resting heart rate (d; n = 7 mice per group), and body weight (e; n = 10 mice per group) in control and PSN*^Npy2r^*-ablated mice, showing no significant differences between groups. Unpaired Welch’s t-tests. b, P = 0.8338; c, P = 0.2581; d, P = 0.0949; e, P = 0.4619. (f) Schematic illustrating treadmill exercise test on control and PSN*^Npy2r^*-ablated mice with telemetry implantation for wireless recording of ECG or diaphragm EMG. (g) Schematic illustrating wireless diaphragm EMG recording using an implanted telemetry transmitter connected to custom-made bipolar electrodes positioned against the diaphragm (adapted from Hérent et al., 2020). (h) Representative simultaneous recordings of airflow and diaphragm EMG in a control telemetry implanted mouse, showing that diaphragm EMG bursts correspond to the inspiratory phase of individual breaths. (i) Representative diaphragm EMG and integrated EMG traces from control and PSN*^Npy2r^*-ablated mice before and during treadmill running. (j, k) Time courses of respiratory rate aligned to running onset (j) and running offset (k), with time zero indicating the onset or offset of running, respectively (n = 6 mice per group). Arrow indicates reaching steady speed. (l, m) Quantification of mean respiratory rate during the first 2 min after running onset (l) and throughout the entire running period (m) in control and PSN*^Npy2r^*-ablated mice (n = 6 mice per group). Unpaired Welch’s t-tests. l, P = 0.1776; m, P = 0.6691. (n, o) Time courses of normalized diaphragm EMG amplitude aligned to running onset (n) and offset (o). Diaphragm EMG amplitude was normalized to the mean amplitude during the 10min pre-running baseline for each mouse (n = 6 mice per group). (p, q) Quantification of mean normalized diaphragm EMG amplitude during the first 2 min after running onset (p) and throughout the entire running period (q) in control and PSN*^Npy2r^*-ablated mice (n = 6 mice per group). Unpaired Welch’s t-tests; p, *P = 0.0335; q, *P = 0.0134. (r, s) Time courses of heart rate aligned to running onset (r) and running offset (s), with time zero indicating the onset or offset of running, respectively (n = 7 control and 6 DTA mice). (t, u) Quantification of mean heart rate throughout the entire running period (t) and the half-time (*t_1/2_*) of heart rate recovery (u), (n = 7 control and 6 DTA mice). Unpaired Welch’s t-tests; t, P = 0.7353; u, *P = 0.0112.

We performed WBP and ECG telemetry recordings in both control and PSN*^Npy2r^*-ablated mice. Under basal conditions, we detected no statistically significant differences in breathing frequency, tidal volume, or heart rate between the two groups (Fig. 4b-d). The two groups also showed comparable body weights and locomotor activity in the open-field test (Fig. 4e and Extended Data Fig. 7d-f). These results suggest that PSN*^Npy2r^* are not required for maintaining basal cardiorespiratory function and spontaneous locomotor activity.

The absence of detectable phenotypes under basal conditions led us to hypothesize that these neurons may play a more prominent role during physiological challenges. Exercise imposes substantial demands on the cardiopulmonary system and represents a natural physiological challenge essential for animal survival. We therefore investigated whether PSN*^Npy2r^* neurons contribute to cardiorespiratory regulation during exercise. Control and PSN*^Npy2r^*-ablated mice were trained to run on a treadmill and subsequently tested using a forced-running protocol (20° incline, constant speed of 20 m/min) (Fig. 4f). To monitor respiratory activity during treadmill running, we adapted a customized wire electrode that could be attached to the mouse diaphragm^19^ and connected it to an implantable biopotential telemetry device, enabling diaphragm electromyography (EMG) recordings without external tethers (Fig. 4g). We validated the signals acquired using this device through simultaneous WBP recordings, which showed that recorded EMG bursts closely corresponded to the inspiratory phases of individual breaths (Fig. 4h and Extended Data Fig. 7i).

Using this method, we monitored diaphragm EMG activity throughout the running protocol. In both control and PSN*^Npy2r^*-ablated mice, breathing frequency and diaphragm EMG burst amplitude increased significantly shortly after running onset, remained relatively stable during running at a constant speed, and rapidly returned to baseline after exercise (Fig. 4i-q), consistent with the greater respiratory effort required to meet metabolic demands. We observed no significant difference in breathing frequency between the two groups (Fig. 4j-m), however, the increase in diaphragm EMG amplitude was significantly greater in PSN*^Npy2r^*-ablated mice (Fig. 4i and n-q). The excessive elevation in diaphragm EMG amplitude emerged shortly after mice began running, even before reaching the steady speed, and persisted throughout the running period. These results suggest that PSN*^Npy2r^* neurons are recruited to limit respiratory motor output during sustained exercise.

We also used ECG telemetry to monitor heart rate during running. Heart rate rose up to ∼800 beats/min shortly after running began, and we did not observe significant heart rate difference between control and PSN*^Npy2r^*-ablated mice during running (Fig. 4r-t). Previous studies have shown that parasympathetic activity can exert a relatively modest effect on heart rate during sustained exercise^20,21^, which may explain why PSN*^Npy2r^* ablation affected respiratory activity but not heart rate during running. In contrast, parasympathetic activity plays an important role in heart rate recovery (HRR) following exercise^22^. We found that HRR was significantly delayed in PSN*^Npy2r^*-ablated mice, with the half time (*t*_1/2_) of HRR significantly higher than this of control mice after running (Fig. 4u and Extended Data Fig. 7j, k). Running performance did not differ between control and PSN*^Npy2r^*-ablated mice, regardless of whether they carried telemetry implants (Extended Data Fig. 7g, h). Together, these results demonstrate that PSN*^Npy2r^* contribute to limiting excessive respiratory muscle activation during exercise and facilitate efficient HRR afterward.

### Loss of PSN*^Npy2r^* elevates cardiopulmonary stress response following exercise

During endurance exercise, both cardiac output and ventilation increase to accommodate the elevated metabolic needs of the body, potentially increasing mechanical stress on the lungs, particularly at the alveoli-capillary interface. A neuronal mechanism that limits excessive respiratory and cardiovascular output increases may therefore help reduce exercise-associated cardiopulmonary stress. To test this possibility, we performed RNA-seq on lung tissues collected from control and PSN*^Npy2r^*-ablated mice one hour after exercise (Fig. 5a). In the lungs of ablated mice, multiple genes associated with cellular or mechanical stress responses were significantly upregulated compared with controls, including *Nr4a2*, *Atf3*, *Hspa1a*, *Hspa1b*, *Abra*, *Xirp1*, and *Flnc* (Fig. 5b) ^23–27^. We further validated the increased expression of two stress-inducible heat-shock protein genes, *Hspa1a* and *Hspa1b*, using quantitative PCR (Fig. 5c). Interestingly, these two genes were also upregulated in the right ventricles of PSN*^Npy2r^*-ablated mice following exercise, suggesting an elevated stress response in the heart as well (Fig. 5d, e). Together, these results suggest that the PSN*^Npy2r^*-mediated cardiorespiratory regulation contributes to attenuating exercise-associated stress responses in both the pulmonary and cardiovascular systems.

**Fig. 5.**
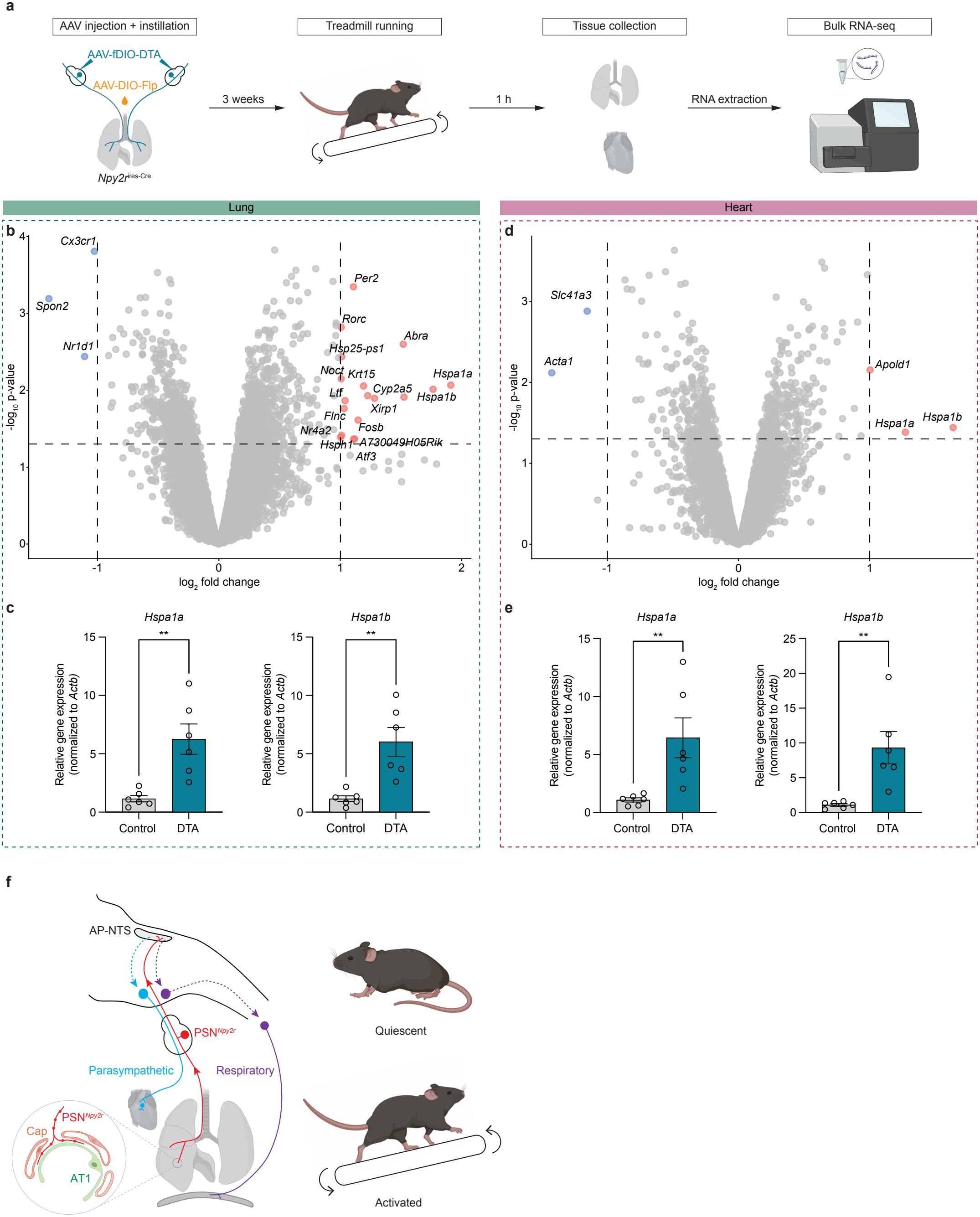
Loss of PSN*^Npy2r^* enhances exercise-induced cardiopulmonary stress responses. (a) Schematic illustrating the experimental workflow for bulk RNA sequencing (RNA-seq). Control and PSN*^Npy2r^*-ablated mice underwent treadmill exercise 3 weeks after viral delivery, and lung and heart tissues were collected 1 h after exercise for RNA extraction and sequencing. (b, d) Volcano plots showing differential gene expression in the lung (b) and heart (d) of PSN*^Npy2r^*-ablated mice relative to controls following exercise. Significantly up- and downregulated genes are labeled. (c, e) Quantitative reverse transcription PCR (RT-qPCR) analysis of *Hspa1a* and *Hspa1b* expression in the lung (c) and heart (e) of control and PSN*^Npy2r^*-ablated mice collected 1 h after exercise. Relative gene expression was calculated using the 2^-ΔΔCt^ method, with Ct values normalized to *Actb* and the mean ΔCt of the control group used as the reference (n = 6 mice per group). Mann-Whitney test. **P = 0.0022 for all four comparisons. (f) Proposed model illustrating alveolar interstitium-innervating PSN*^Npy2r^* neurons coordinate respiratory and cardiovascular regulation through parallel downstream pathways. These neurons play minimal roles under basal conditions but are recruited during exercise to regulate cardiorespiratory functions.

## Discussion

In this study, we identified a population of lung-innervating vagal sensory neurons that regulates both respiratory and cardiovascular functions. Selective activation of PSN*^Npy2r^* induced profound respiratory suppression, bradycardia, and hypotension, whereas activation of their cardiac counterparts did not elicit comparable responses. Although these neurons were dispensable for maintaining basal cardiorespiratory function, their ablation resulted in excessive respiratory motor output during exercise, delayed HRR afterward, and elevated cellular stress responses in both the lungs and heart. Exercise represents a prominent behavioral challenge, during which ventilation and cardiac output increase substantially to meet the metabolic demands of active muscles. Multiple feedforward and feedback mechanisms have been identified that drive these increases in cardiorespiratory functions during exercise^28,29^. However, breathing and heart beating are both energy-consuming physiological processes, and their increased activity during exercise also imposes greater mechanical demand on the lungs and heart. Less is known about how the body balances the need for increased cardiorespiratory output with the need to prevent excessive activity during exercise and facilitate efficient recovery afterward. Our findings reveal a previously unrecognized role of pulmonary sensory neurons in coordinating respiratory and cardiovascular regulation during exercise and recovery, potentially protecting the cardiopulmonary system from excessive physiological stress. HRR following exercise has been widely used as an indicator of cardiorespiratory fitness and autonomic function and is associated with cardiovascular health and disease prognosis^22,30,31^. To our knowledge, our findings identify the first molecularly defined sensory pathway that contributes to this important physiological process.

The prominent roles of PSN*^Npy2r^* during exercise and recovery, together with the lack of phenotype under basal conditions, suggest that these neurons detect physiological changes associated with exercise. An important future direction is to identify the exercise-associated signals that activate these neurons and the underlying molecular and cellular mechanisms. Our results provide valuable insights into the mechanisms. The excessive increase of diaphragm EMG amplitude in PSN*^Npy2r^*-ablated mice emerged shortly after the animals started running and persisted throughout the running period. This temporal pattern suggests that the relevant sensory signals are present early during exercise, rather than gradually accumulating over prolonged physical activity. Such a pattern makes slowly accumulating metabolic products less likely to be the primary signals responsible for this regulation. The terminal location and structure of PSN*^Npy2r^* resemble the “juxtacapillary receptors” or Type J receptors described by Pantial in the 1970s. It was proposed that these neurons may be activated during exercise by increased interstitial pressure or edema caused by a rise in pulmonary capillary pressure^32,33^. Although a significant edema is unlikely to be present at the beginning of exercise, pulmonary capillary pressure may increase quickly due to an increase in cardiac output. Both increased ventilation and pulmonary blood flow can impose greater mechanical forces on the alveoli-capillary interface. Because PSN*^Npy2r^* do not prominently express mechanotransduction channels PIEZO1 or PIEZO2^3,4,9^, any intrinsic mechanosensitivity would likely depend on alternative mechanotransduction mechanisms. Alternatively, these neurons may detect mechanical changes indirectly through signaling molecules released by non-neuronal cells in the lungs. Several cell types within the alveolar compartment, including epithelial cells, endothelial cells, fibroblasts, and macrophages, have been shown to respond to mechanical stimuli^34–37^. Our anatomical analysis revealed that PSN*^Npy2r^* terminals reside in the interstitial space between alveolar epithelial and capillary endothelial cells, positioning them to receive signals from these cells. Future studies examining the intrinsic mechanosensitivity of PSN*^Npy2r^*, their signaling interactions with surrounding lung cells, and the physiological activities of these cells during exercise will help elucidate the molecular and cellular mechanisms underlying this sensory regulation of cardiorespiratory function.

The profound respiratory and cardiovascular suppression induced by PSN*^Npy2r^* activation resembles the classical Bezold-Jarisch reflex (BJR), an inhibitory cardiopulmonary reflex characterized by bradycardia, hypotension, and respiratory suppression^38^. Traditionally attributed to activation of cardiac vagal sensory neurons, BJR has been implicated in reflex syncope and episodes of bradycardia and hypotension associated with myocardial ischemia and reperfusion, particularly during inferior-wall myocardial infarction^39^. A previous study showed that optogenetic activation of *Npy2r*-lineage vagal sensory neurons through an optical fiber positioned over the AP induced similar cardiorespiratory responses and syncope-like behavior, which were attributed primarily to cardiac *Npy2r*^+^ sensory neurons^16^. However, our organ-specific manipulations revealed that activating PSN*^Npy2r^*, but not CSN*^Npy2r^*, reproduced these cardiorespiratory responses. Although we cannot exclude the possibility that a subset of CSN*^Npy2r^* may elicit similar responses due to potentially incomplete viral targeting, we found that PSN*^Npy2r^* also project to the AP, albeit at a lower density. Therefore, photostimulation directed toward the AP in the previous study may have recruited PSN*^Npy2r^* projections in addition to CSN*^Npy2r^* projections.

These findings raise the possibility that pulmonary sensory neurons contribute to BJR-like cardiorespiratory responses in pathological conditions. Importantly, cardiac dysfunction can alter pulmonary hemodynamics. For example, myocardial infarction complicated by left ventricular dysfunction can increase pulmonary venous and capillary pressures, leading to pulmonary congestion and edema. Previous studies have demonstrated that pulmonary vagal sensory neurons can respond to such changes in the pulmonary vasculature and surrounding tissue^33,40^. Thus, a lung-brain sensory pathway could potentially contribute to reflex cardiorespiratory regulation during cardiac disease, even when the primary pathological insult originates in the heart. Whether PSN*^Npy2r^* respond to these changes or mediate the classical BJR elicited by chemical stimuli such as phenylbiguanide, remains to be determined. Moreover, whether other populations of pulmonary or cardiac sensory neurons, or neurons innervating other organs also contribute to this reflex requires further investigation. If multiple sensory pathways can trigger BJR-like responses, it would be important to determine whether they converge onto common downstream neural circuits or engage distinct circuits to generate similar physiological outputs.

Our findings also raise important questions about the potential involvement of PSN*^Npy2r^* in pulmonary diseases. Many lung diseases, including chronic obstructive pulmonary disease (COPD), pulmonary fibrosis, infections, and lung cancer, are associated with inflammation and/or tissue remodeling that can substantially alter the alveolar microenvironment^41–44^. These pathological changes may alter the properties and activities of PSN*^Npy2r^* through changes in their local cellular environment. Consistent with this possibility, a recent study demonstrated that lung cancer induces transcriptional remodeling of *Npy2r*^+^ pulmonary sensory neurons and alters their functional interactions with the lung microenvironment^45^. Exercise intolerance is a common manifestation of many pulmonary diseases and can substantially impair patients’ quality of life^46,47^. In addition to inducing cardiorespiratory suppression, we found that PSN*^Npy2r^* activation markedly reduced locomotor activity in freely moving mice. Therefore, excessive activation of these neurons under pathological conditions may contribute to exercise intolerance through both suppression of cardiorespiratory function and alterations in locomotor behavior. On the other hand, impaired HRR is frequently observed in patients with COPD and pulmonary fibrosis and has been associated with disease severity and poor prognosis^48,49^. Our identification of a pulmonary sensory pathway that facilitates HRR raises the possibility that dysfunction of this pathway may contribute to abnormal cardiovascular recovery in these conditions. Investigating how PSN*^Npy2r^* and their associated neural circuits change across different stages of pulmonary disease and determining whether these changes contribute causally to altered cardiorespiratory regulation and exercise intolerance, may provide new insights into disease pathophysiology and potentially reveal opportunities for diagnosis, prognosis, disease monitoring, and therapeutic intervention.

## Acknowledgements

We thank Liqun Luo, Stephen D. Liberles, and Anoj Ilanges for feedback on this manuscript. We thank Christina Christoforou and Janelia Project Technical Resources for assistance with light-sheet microscopy, Janelia Advanced Imaging Center (AIC) for assistance with confocal microscopy, Janelia Vivarium for animal care and breeding, and Janelia Viral Tools Core for AAV production. We also thank all members of the Liu lab for experimental support and helpful discussions. This work was supported by the Howard Hughes Medical Institute through its support of the Janelia Research Campus. R.F. was supported by the Howard Hughes Medical Institute Cech Fellows Program.

## Author contributions

J.L. and Y.L. conceived the study, designed the experiments, analyzed the data, and wrote the manuscript. J.L. led and performed all experiments. T.F. performed lung immunostaining and imaging and supervised the quantification of nerve terminal endings, to which R.F. contributed.

---

**Extended Data Fig. 1.**
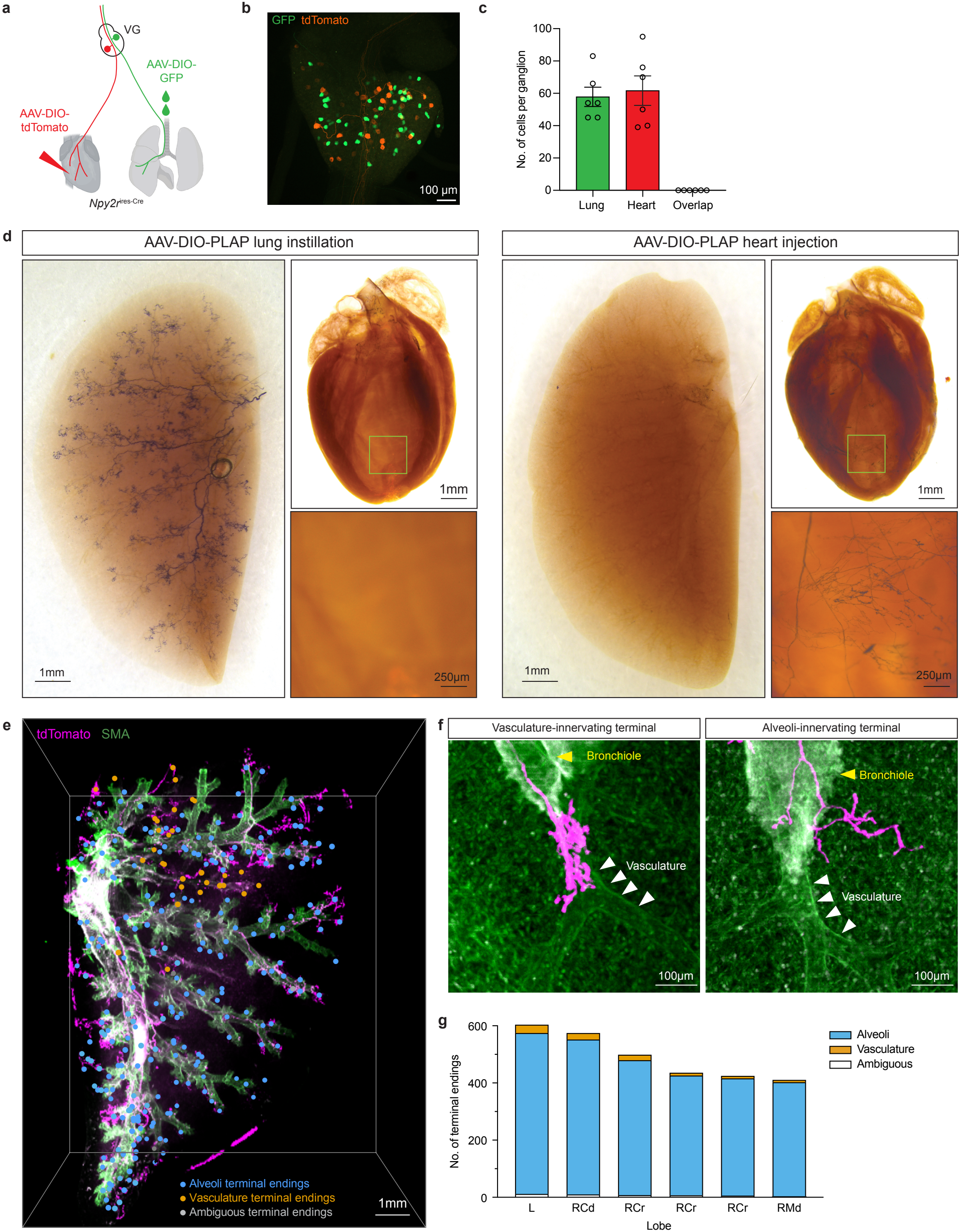
Organ-specific targeting reveals largely non-overlapping populations of pulmonary and cardiac *Npy2r⁺* vagal sensory neurons. (a) Schematic illustrating dual labeling with organ-specific targeting of pulmonary and cardiac *Npy2r⁺* vagal sensory neurons via intratracheal instillation of AAV-DIO-GFP and myocardial injection of AAV-DIO-tdTomato, respectively, in *Npy2r*^ires-Cre^ mice. (b) Representative image (maximum-intensity projection) of a vagal ganglion with dual labeling, showing endogenous GFP and tdTomato fluorescence in largely non-overlapping populations of pulmonary and cardiac *Npy2r⁺* sensory neurons. (c) Quantification of GFP⁺ (lung-innervating), tdTomato⁺ (heart-innervating), and double-labeled neurons per ganglion. Each dot represents one ganglion. (d) Representative images of cleared left lung lobes and hearts following whole-mount alkaline phosphatase staining. Intratracheal delivery of AAV-DIO-PLAP labeled pulmonary *Npy2r⁺* vagal sensory terminals with no detectable labeling in the heart (left), whereas myocardial injection labeled cardiac *Npy2r⁺* vagal sensory terminals with minimal labeling in the lung (right). (e) Representative volumetric light-sheet fluorescence image of a cleared left lung lobe following whole-mount immunostaining, showing the distribution of pulmonary *Npy2r⁺* sensory axons and their terminal endings. Each dot represents one cluster of terminal endings with inter-ending distance < 125 μm. (f) Representative images of vasculature-innervating and alveoli-innervating pulmonary *Npy2r⁺* sensory terminals. (g) Quantification of vasculature-innervating and alveoli-innervating *Npy2r⁺* sensory terminals, revealing that the vast majority innervate alveoli. L: left lobe, RCd: right caudal lobe, RCr: right cranial lobe, RMd: right medial lobe.

**Extended Data Fig. 2.**
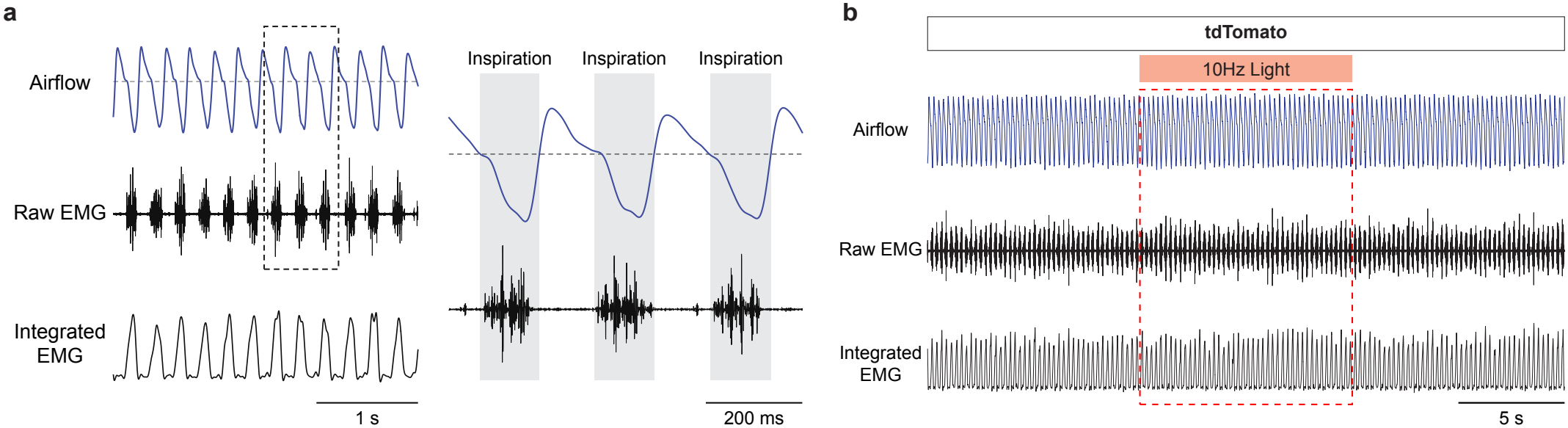
Simultaneous recordings of respiratory airflow and diaphragm EMG. (a) Representative traces of airflow and diaphragm EMG, showing that diaphragm EMG bursts correspond to the inspiratory phase of individual breaths. (b) Representative simultaneous recordings of respiratory airflow and diaphragm EMG during optogenetic stimulation in a tdTomato-expressing control mouse, showing no changes in either respiratory airflow or diaphragm EMG activity.

**Extended Data Fig. 3.**
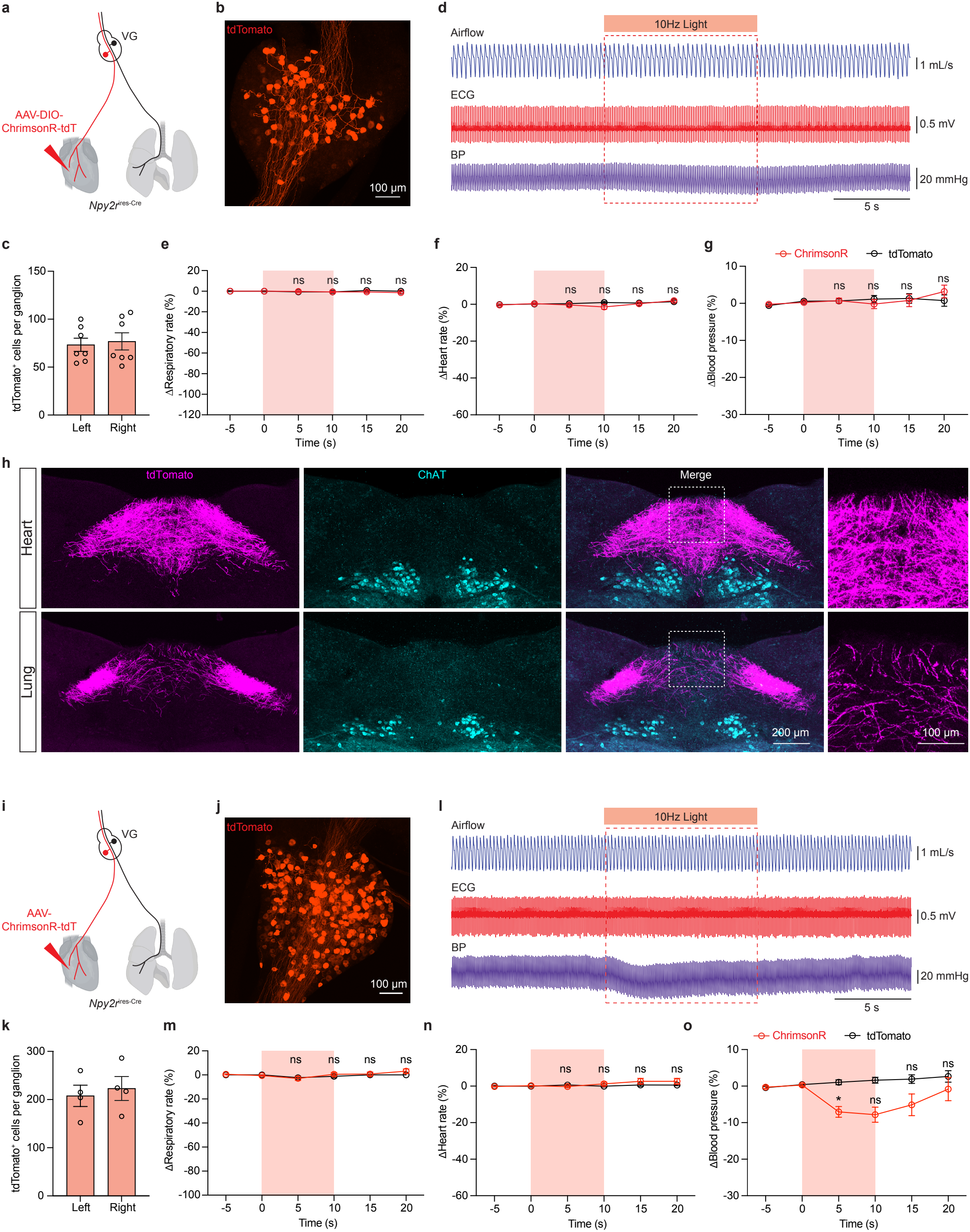
Activating CSN*^Npy2r^* does not trigger a similar cardiorespiratory suppression. (a) Schematic illustrating organ-specific targeting of CSN*^Npy2r^* via myocardial injection of AAV-DIO-ChrimsonR-tdTomato in *Npy2r*^ires-Cre^ mice. (b) Representative image (maximum-intensity projection) of a vagal ganglion showing tdTomato labeled CSN*^Npy2r^* neurons. (c) Quantification of tdTomato⁺ CSN*^Npy2r^* neurons. Each dot represents one ganglion. (d) Representative traces of airflow, ECG, and BP during optogenetic activation of CSN*^Npy2r^*. (e-g) Quantification of changes in respiratory rate (e), heart rate (f), and blood pressure (g) during and after optogenetic stimulation of CSN*^Npy2r^* (n = 8 ChrimsonR and 4 tdTomato mice). No significant differences were observed between ChrimsonR and tdTomato controls at any time point. Two-way ANOVA with Geisser–Greenhouse correction, followed by Šídák’s multiple comparisons test. (e) At 5 s, P > 0.9999; at 10 s, P = 0.8196; at 15 s, P = 0.8745; at 20 s, P > 0.9999. (f) At 5 s, P > 0.9999; at 10 s, P = 0.7907; at 15 s, P > 0.9999; at 20 s, P = 0.0533. (g) At 5 s, P > 0.9999; at 10 s, P = 0.8930; at 15 s, P = 0.9968; at 20 s, P = 0.9903. (h) Representative image showing the central projections of CSN*^Npy2r^* and PSN*^Npy2r^* in the AP-NTS region of the brainstem. (i) Schematic illustrating organ-specific targeting of pan-CSN via myocardial injection of AAV-ChrimsonR-tdTomato in *Npy2r^ires-Cre^* mice. (j) Representative image (maximum-intensity projection) of a vagal ganglion showing tdTomato^+^ neurons labeled with the strategy depicted in (i). (k) Quantification of tdTomato⁺ neurons labeled with strategy depicted in (i). Each dot represents one ganglion. (l) Representative traces of airflow, ECG, and BP during optogenetic stimulation of pan-CSN. (m-o) Quantification of changes in respiratory rate (m), heart rate (n), and blood pressure (o) during and after optogenetic stimulation of pan-CSN (n = 4 ChrimsonR and 4 tdTomato mice). Two-way ANOVA with Geisser–Greenhouse correction, followed by Šídák’s multiple comparisons test. (m) At 5 s, P = 0.9998; at 10 s, P = 0.9418; at 15 s, P = 0.9986; at 20 s, P = 0.6915. (n) At 5 s, P = 0.9449; at 10 s, P = 0.8633; at 15 s, P = 0.9064; at 20 s, P = 0.8723. (o) At 5 s, *P = 0.0396; at 10 s, P = 0.0831; at 15 s, P = 0.4516; at 20 s, P = 0.9431.

**Extended Data Fig. 4.**
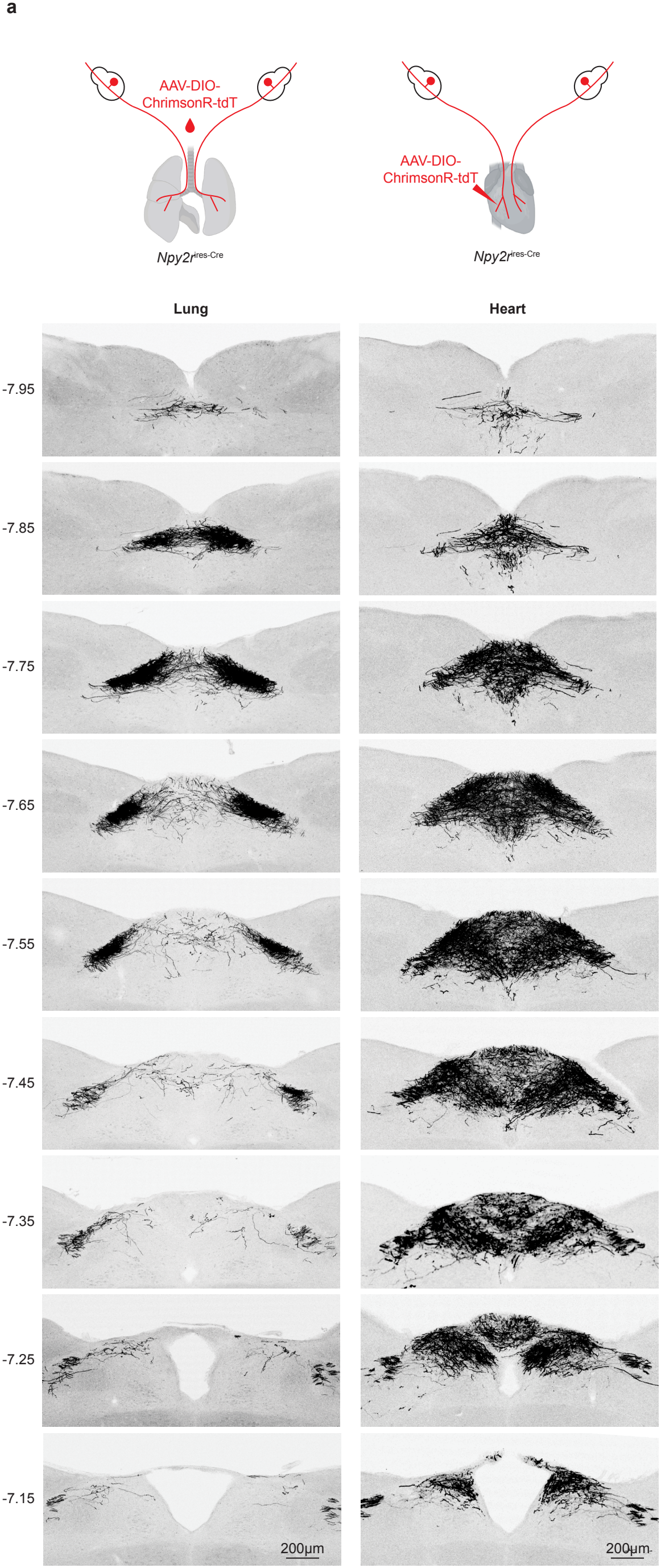
Central projections of PSN*^Npy2r^* and CSN*^Npy2r^* in the brainstem AP-NTS region. (a) Representative brainstem images at the indicated Bregma levels along the rostro-caudal axis, showing central projections of PSN*^Npy2r^* and CSN*^Npy2r^* labeled by intratracheal instillation and myocardial injection of AAV-DIO-ChrimsonR-tdTomato, respectively, in *Npy2r*^ires-Cre^ mice. Both left and right vagal ganglia were labeled using this approach.

**Extended Data Fig. 5.**
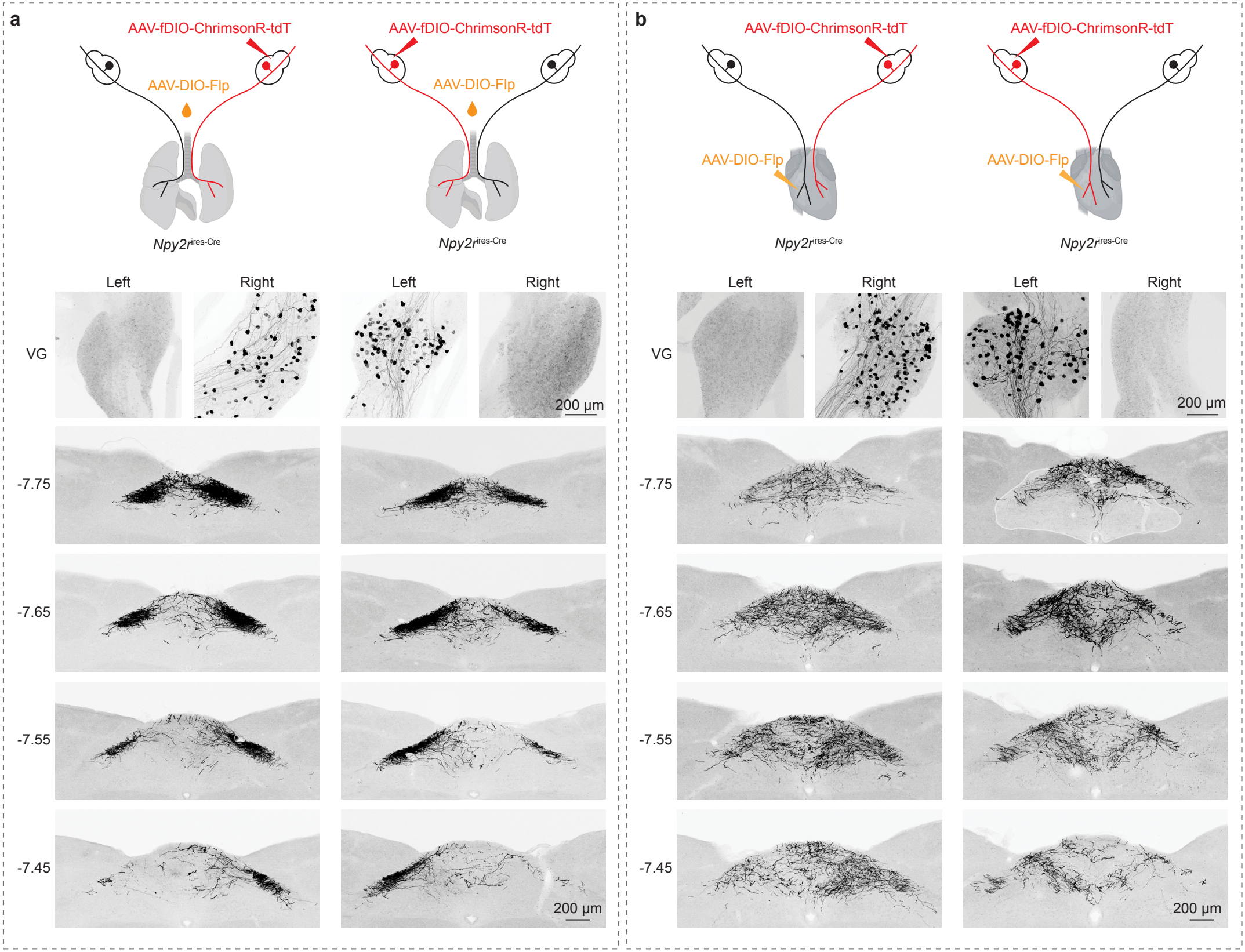
Bilateral brainstem projections of unilaterally labeled PSN*^Npy2r^* and CSN*^Npy2r^*. (a, b) Bilateral brainstem projections of PSN*^Npy2r^* (a) and CSN*^Npy2r^* (b) following unilateral targeting. Top, schematics illustrating intersectional viral-genetic approach for neuronal targeting. Unilateral vagal ganglion injection of AAV-fDIO-ChrimsonR-tdTomato was combined with intratracheal instillation (a) or myocardial injection (b) of AAV-DIO-Flp. Middle, representative images (maximum-intensity projection) of bilateral vagal ganglia showing tdTomato expression restricted to the injected ganglion, with no detectable labeling in the contralateral ganglion. Bottom, representative brainstem images at the indicated Bregma levels along the rostro-caudal axis, showing bilateral central projections originating from either the left or right vagal ganglion.

**Extended Data Fig. 6.**
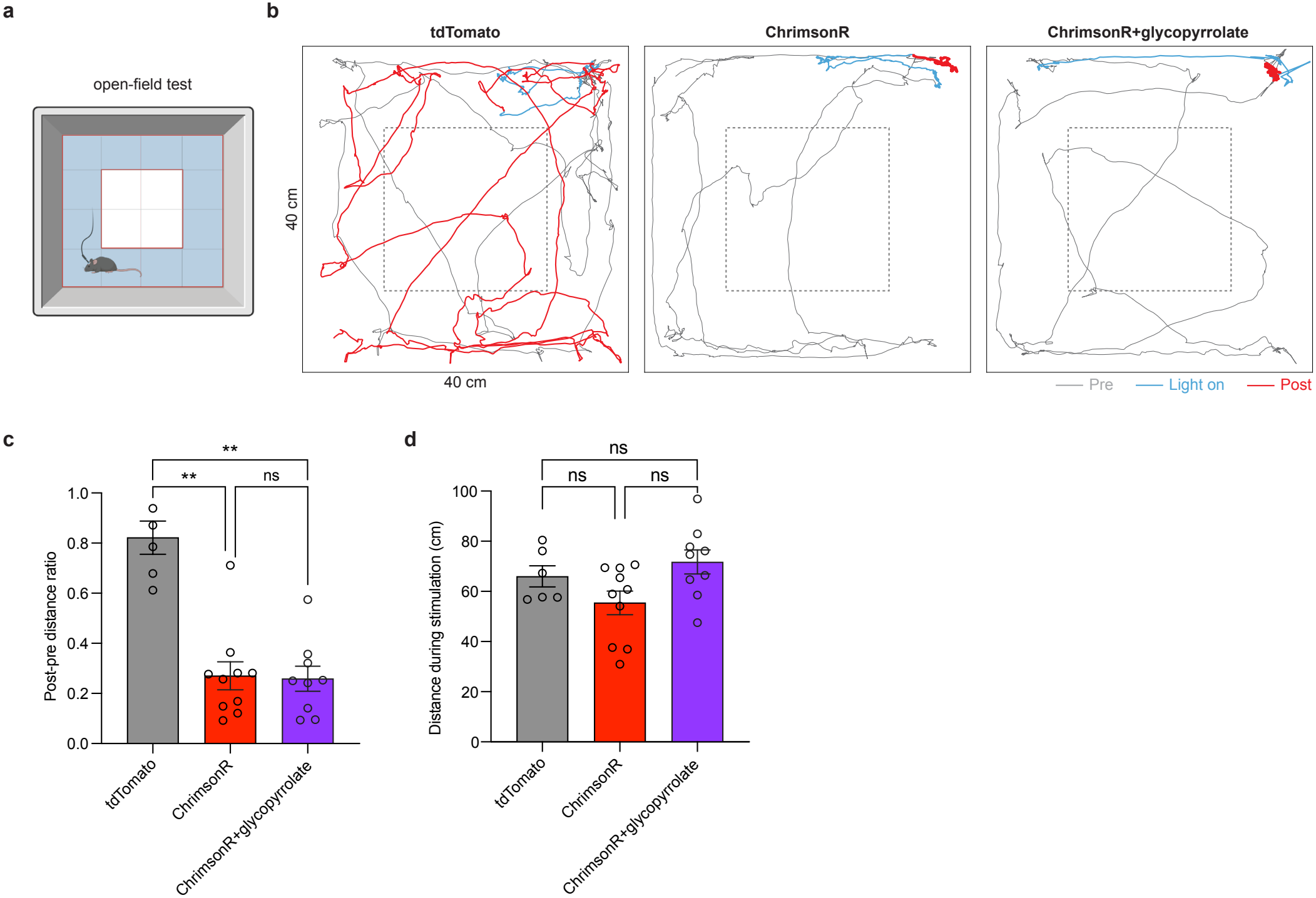
PSN*^Npy2r^* activation suppresses locomotor activity in unanesthetized mice. (a) Schematic illustrating the open field test combined with optogenetic stimulation in unanesthetized mice. (b) Representative locomotor trajectories from tdTomato, ChrimsonR, and ChrimsonR + glycopyrrolate mice. Trajectories are color-coded to indicate the 60s pre-stimulation period (gray), 10s photostimulation period (light blue), and 60s post-stimulation period (red). Dashed squares indicate the center zone. (c) Quantification of the ratio of post-stimulation to pre-stimulation distance traveled in tdTomato (n = 6 mice), ChrimsonR (n = 10 mice), and ChrimsonR + glycopyrrolate (n = 9 mice) groups. Kruskal–Wallis test followed by Dunn’s multiple comparisons test; tdTomato vs. ChrimsonR, **P = 0.0067; tdTomato vs. ChrimsonR + glycopyrrolate, **P = 0.0048; ChrimsonR vs. ChrimsonR + glycopyrrolate, P > 0.9999. (d) Quantification of distance traveled during the 10 s photostimulation period in tdTomato (n = 6 mice), ChrimsonR (n = 10 mice), and ChrimsonR + glycopyrrolate (n = 9 mice) groups. Kruskal–Wallis test followed by Dunn’s multiple comparisons test; tdTomato vs. ChrimsonR, P = 0.9778; tdTomato vs. ChrimsonR + glycopyrrolate, P > 0.9999; ChrimsonR vs. ChrimsonR + glycopyrrolate, P = 0.1191.

**Extended Data Fig. 7.**
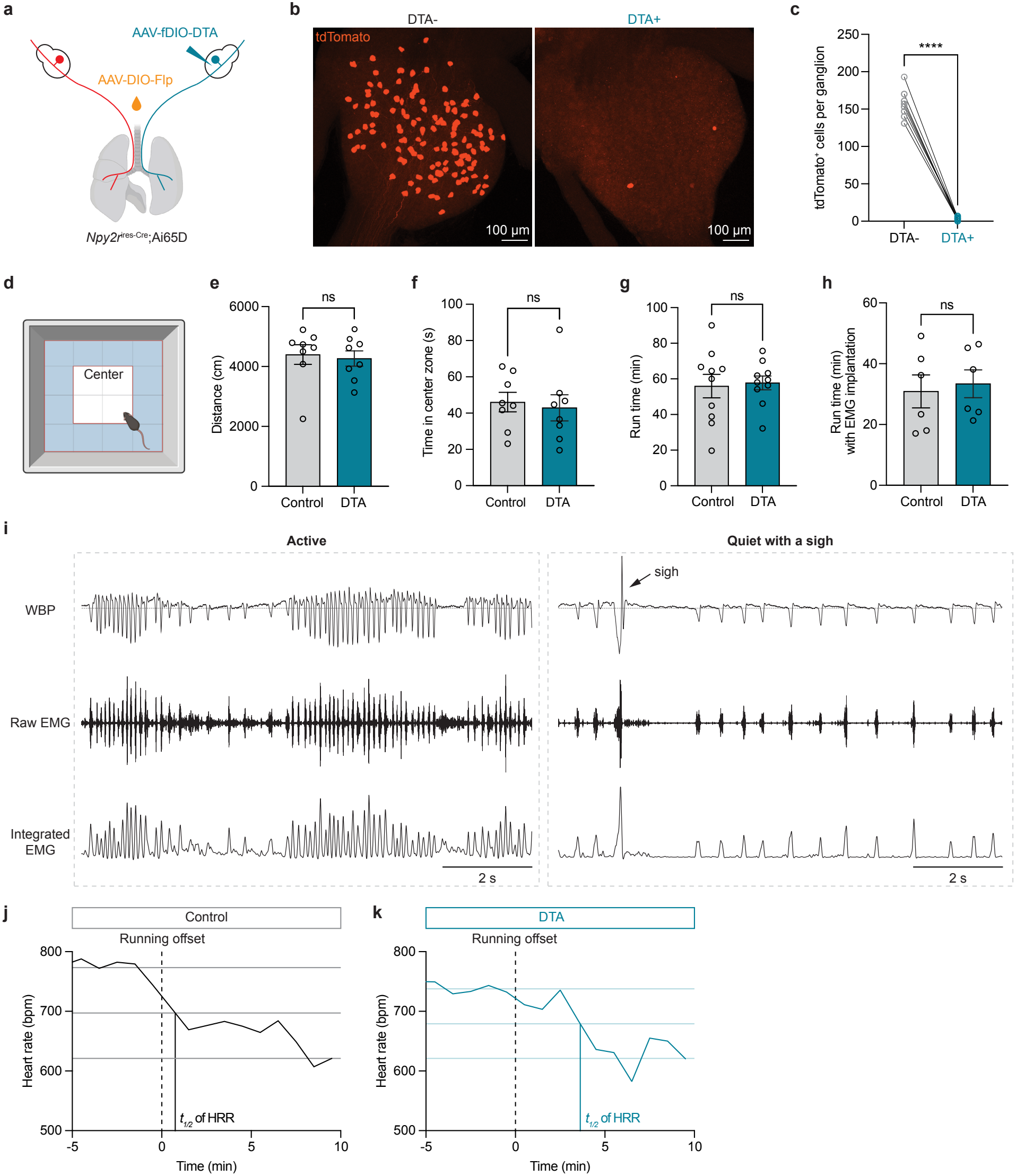
Validation of PSN*^Npy2r^* ablation and preservation of baseline locomotor and exercise performance. (a) Schematic illustrating an experiment assessing ablation efficiency. PSN*^Npy2r^* neurons were ablated unilaterally in *Npy2r*^ires-Cre/*+*;^Ai65D (RC::FL-tdTomato) mice, by combining intratracheal instillation of AAV-Syn-DIO-Flp with unilateral vagal ganglion injection of AAV-Syn-fDIO-DTA. Ai65 is a dual-recombinase-dependent tdTomato reporter line requiring both Cre and Flp recombination. The contralateral uninjected ganglion served as an internal control. (b) Representative images (maximum-intensity projection) of bilateral vagal ganglia showing tdTomato-labeled neurons. Only a few tdTomato⁺ neurons remained in the DTA-injected ganglion, compared with approximately 150 labeled neurons in the contralateral uninjected ganglion, indicating efficient ablation. (c) Quantification of tdTomato⁺ neurons in DTA-injected and contralateral uninjected vagal ganglia (n = 8 mice; 4 right-sided and 4 left-sided injections). Paired t-test. ****P < 0.0001. (d-f) Assessment of baseline locomotor activity in control and PSN*^Npy2r^*-ablated mice. (d) Schematic illustrating the open-field test. Quantification of total distance traveled in 10 minutes (e) and time spent in the center zone in 10 minutes (f) showed no significant differences between groups (n = 8 mice per group). Unpaired Welch’s t-tests. e, P = 0.7559; f, P = 0.7308. (g, h) Quantification of treadmill running time to exhaustion in control and PSN*^Npy2r^*-ablated mice without telemetry implantation (g; n = 10 mice per group) or with diaphragm EMG telemetry implantation (h; n = 6 mice per group). No significant differences were detected between groups under either condition. Unpaired Welch’s t-tests. g, P = 0.8169; h, P = 0.7322. (i) Representative simultaneous recordings of airflow (WBP) and diaphragm EMG (telemetry implant) from a control mouse under an active state (left) and a quiet state featuring a sigh (right). (j, k) Representative heart rate traces illustrating the determination of heart rate recovery half-time (*t_₁/₂_*) in a control mouse (j) and a PSN*^Npy2r^*-ablated mouse (k).

## Methods

### Animals

All animal procedures were performed in accordance with protocols approved by the Institutional Animal Care and Use Committee (IACUC) of the Howard Hughes Medical Institute’s Janelia Research Campus. The following mouse strains were obtained from The Jackson Laboratory: *Npy2r*^ires-Cre^ (Strain #029285), and Ai65D (Strain #021875). *Npy2r*^ires-Cre^ mice were crossed with Ai65D reporter mice to generate *Npy2r*^ires-Cre^;Ai65D offspring. Experiments were performed on mice aged 2-4 months. Male mice were used for all treadmill exercise experiments, whereas mice of both sexes were used for all other experiments.

### Viral vectors

AAV-Syn-DIO-ChrimsonR-tdTomato (#62723), AAV-Syn-ChrimsonR-tdTomato (#59171), and AAV-CAG-fDIO-ChrimsonR-tdTomato (#130909) were obtained from Addgene. AAV-Syn-DIO-Flp, AAV-Syn-fDIO-DTA and AAV-Syn-DIO-PLAP were generated specifically for this study. AAV-CAG-DIO-tdTomato and AAV-CAG-DIO-GFP were obtained from the Janelia Viral Tools Core. All AAV vectors were used at a titer of approximately 1 × 10¹³ genome copies per milliliter (GC/mL).

### Intratracheal instillation

Animals were anesthetized with 3% isoflurane in induction chamber and then placed on an intubation stand (Rodent Tilting Workstand, Hallowell EMC). Light from a microscope illuminator was placed gently against the neck. The mouse’s mandible was lifted, and tongue was extended with a Q-tip. Vocal cord was visualized with a speculum and an intubation tube (1-inch 20-G disposable catheter, Fisher Scientific) was inserted into the trachea with a guide wire (Mouse Intubation Pack, Hallowell EMC).

Following tracheal intubation as described above, AAV was delivered directly into the lungs through the catheter. For each mouse, 10 μL of AAV stock solution was mixed with 20 μL of PBS, resulting in a total instillation volume of 30 μL. The AAV mixture was slowly instilled through the catheter in 10 μL increments. Once the entire volume had entered the lungs, the catheter was gently withdrawn.

### Vagal ganglion injection

After intratracheal intubation, animals were then connected to a PhysioSuite system (Kent Scientific) delivering room air at a flow rate of 150 mL/min, with 1.5–2% isoflurane to maintain anesthesia. The vagal ganglia were surgically exposed through an incision in the neck. Following exposure of the vagal ganglia, animals were mechanically ventilated at a respiratory rate of 100 breaths/min and an airway pressure of 13 cmH₂O to minimize respiratory motion during injection. Glass micropipettes were loaded with AAV solution containing 0.05% Fast Green dye for visualization. A total volume of 200 nL was injected into each vagal ganglion at a rate of 20 nL/min using a microinjection syringe pump equipped with a SMARTouch controller (World Precision Instruments, UMP3T-1).

### Intramyocardial injection

After intratracheal intubation, animals were connected to a PhysioSuite system (Kent Scientific) delivering room air at a flow rate of 150 mL/min, with 1.5–2% isoflurane to maintain anesthesia. Before surgical exposure of the heart, animals were mechanically ventilated at a respiratory rate of 100 breaths/min and an airway pressure of 13 cmH₂O. The heart was exposed by blunt dissection of the intercostal muscles between the third and fourth ribs on the left side, followed by opening of the pericardium. AAV solution containing 0.05% Fast Green dye for visualization was injected directly into the myocardium at multiple sites distributed across the heart to achieve broad coverage. A total volume of 3.5 μL was administered per mouse, with approximately 200 nL delivered at each injection site at a rate of 20 nL/s using a microinjection syringe pump equipped with a SMARTouch controller (World Precision Instruments, UMP3T-1). Care was taken to avoid injection into the cardiac chambers, particularly the right ventricle due to its relatively thin myocardial wall, as well as visible coronary vessels.

### Drug administration

Glycopyrrolate (Sigma-Aldrich, SML0029) was dissolved in PBS at a concentration of 1 mg/mL and administered intraperitoneally at a dose of 10 mg/kg body weight.

### Physiological recordings on anesthetized animals

Animals were anesthetized with urethane (20% w/v in PBS, 10 μL/g body weight, intraperitoneally) and positioned supine on a heating pad to maintain body temperature at 37 °C. All physiological signals were acquired using a PowerLab data acquisition system (ADInstruments) and recorded with LabChart software (ADInstruments).

#### Respiratory airflow recording

Mice were intubated using a 1-inch, 20-gauge disposable catheter and connected to a PhysioSuite system (Kent Scientific) delivering compressed air (21% O_2_ + 79% N_2_) at a flow rate of 150 mL/min. Respiratory airflow was measured using a spirometer equipped with a pneumotachograph flow head.

#### Electrocardiogram (ECG) recording

ECG signals were recorded using three subcutaneous needle electrodes (positive, negative, and ground) connected to a Bio Amp (ADInstruments). The positive electrode was placed on the left hindlimb, the negative electrode on the right forelimb, and the ground electrode on the left forelimb.

#### Arterial blood pressure recording

The left common carotid artery was surgically exposed and carefully separated from the adjacent vagus nerve to avoid nerve damage. The artery was ligated near the carotid bifurcation. A Millar Mikro-Tip solid-state pressure catheter (SPR-1000), connected to a Bridge Amp (ADInstruments), was inserted into the common carotid artery and advanced approximately 1 cm toward the heart. Once the pressure sensor was properly positioned, the catheter was secured with a suture to prevent displacement and bleeding at the insertion site during continuous arterial blood pressure recording.

#### Diaphragm electromyography (EMG) recording

Diaphragm EMG activity was recorded using custom-made bipolar contact electrodes, as previously described with modifications^1^. The electrodes were constructed from two Teflon-coated stainless-steel wires (A-M Systems, 793200), each with a 1-mm exposed recording site. The two wires were loosely twisted together, with the exposed recording sites staggered approximately 2 mm apart. Each electrode wire was soldered to a lead wire connected to a Bio Amp (ADInstruments). An abdominal incision was made to expose the abdominal surface of the diaphragm, and the recording electrodes were gently placed in contact with the diaphragm.

#### Optogenetic stimulation

The vagal ganglion was surgically exposed, and an optical cannula (Prizmatix; 250 μm diameter, NA = 0.66) was positioned in direct contact with the ganglion for light delivery. Light stimulation (625 nm, 5 ms pulse width) was delivered for 10 s at a frequency of 10 Hz unless otherwise indicated in the figures. Optogenetic stimulation was triggered by TTL signals generated by the PowerLab system and delivered to an LED light source (Prizmatix, Optogenetics-LED-Orange-Red). The TTL trigger signals were simultaneously recorded in LabChart alongside the physiological signals to precisely identify the onset of light stimulation.

### Physiological data analysis

All signals were analyzed relative to the onset of each optogenetic stimulation train (t = 0 at the first light pulse). Respiratory rate (RR), heart rate (HR), mean blood pressure (MBP) and integrated diaphragm EMG amplitude were quantified in consecutive 5-s windows from −10 s to 20 s and expressed as percentage change from the pre-stimulus baseline (mean of −10 to 0 s).

#### Respiratory rate

Individual breaths were identified by detecting inspiratory peaks in the airflow trace using an automated peak detection algorithm. Detection thresholds were adjusted based on airflow signal amplitude to minimize false detections. Peak-to-peak amplitude was defined as the difference between peak inspiratory and peak expiratory airflow. Windows with a peak-to-peak amplitude below 30% of the median peak-to-peak amplitude across the trial were classified as apnea, and respiratory rate was set to zero. Respiratory rate (breaths/min) was calculated by counting the number of detected breaths within each 5-s window and multiplying by 12.

#### Heart rate

Heartbeats were identified by detecting R waves in the ECG signal using an automated peak detection algorithm. Detection thresholds were adjusted based on ECG signal amplitude to minimize false or missed detections. Heart rate (beats per minute, bpm) was calculated by counting the number of heartbeats within each 5-s window and multiplying by 12.

#### Mean blood pressure

MBP (mmHg) was calculated as the arithmetic mean of the blood pressure signal in each window.

#### Diaphragm EMG

EMG signals were high-pass filtered at 300 Hz. Cardiac artifacts in the EMG signal were removed using a template subtraction method based on the simultaneously recorded ECG. Integrated EMG was obtained by full-wave rectification followed by low-pass filtering at 20 Hz.

### Histology

#### Immunostaining on brain sections

Animals were transcardially perfused with PBS followed by 4% paraformaldehyde (PFA). Brains were dissected and post-fixed overnight in 4% PFA at 4°C, followed by thorough washing with PBS.

For visualization of central projections, serial coronal brainstem sections (50 μm thick) were prepared using a vibratome (Leica VT1200S), and every other section was processed for immunostaining. Sections were blocked in 5% normal donkey serum (NDS) in PBS containing 0.5% Triton X-100 for 30 min at room temperature, followed by overnight incubation at 4°C with goat anti-ChAT (1:200; MilliporeSigma, AB144P) and rabbit anti-RFP (1:500; Rockland, 600-401-379) primary antibodies. Sections were then washed three times for 30 min each in PBS containing 0.5% Triton X-100 and incubated with secondary antibodies for 4 h at room temperature. Secondary antibodies included Cy3-conjugated donkey anti-rabbit IgG Fab fragments (1:500; Jackson ImmunoResearch, 711-167-003) and Alexa Fluor 488-conjugated donkey anti-goat IgG (1:500; Thermo Fisher Scientific, A-11055). Sections were subsequently stained with DAPI (1:1,000), mounted onto glass slides, and imaged using a Zeiss LSM 980 confocal microscope.

For visualization of optical cannula implantation tracks, sagittal brain sections (200 μm thick) were prepared using the same vibratome. Sections were incubated overnight at 4°C in delipidation buffer (LifeCanvas Technologies, DB-500), followed by immunostaining using the same blocking conditions and antibodies described above, except that secondary antibody incubation was performed overnight at 4°C. After immunostaining, sections were immersed in EZ Index^2^ until optically cleared, then mounted onto glass slides, and imaged using a Zeiss LSM 980 confocal microscope.

#### Whole-mount staining on lung lobes

Mouse lungs were perfused with PBS via the pulmonary circulation and subsequently inflated through the trachea with 2% low-melting-point agarose prepared in PBS. The trachea was clamped with fine forceps upon needle withdrawal to retain the agarose in place, and the thoracic cavity was flooded with ice-cold PBS to solidify it. After removal from the body, Lungs were post-fixed overnight in 4% PFA at 4°C. Lobes were separated and processed for immunohistochemistry: Lobes were incubated with anti-RFP antibody (1:500) for 4 days at 37°C, followed by Cy3-conjugated anti-rabbit IgG (1:1000) combined with Alexa Fluor 488-streptavidin (Invitrogen, S32354, 1:1000) to reveal endogenous biotin. Tissue was washed at room temperature, and fluorophores were then cross-linked to the tissue by overnight post-fixation in 4% PFA. Lobes were washed and cleared individually in 20 mL scintillation vials following the CUBIC-L protocol^3^, with the following modifications: tissue was incubated in CUBIC-L (TCI) at 37°C for 6 days, with the solution replaced every other day. For refractive index matching, tissue was washed in PBS and incubated in 50:50 PBS:EasyIndex for 1day, followed by 2 days in 100% EasyIndex. Cleared lobes were embedded in 2% low-melt agarose (Invitrogen) prepared in EasyIndex (LifeCanvas Technologies) in disposable embedding molds and imaged in EasyIndex-matched immersion oil on a SmartSPIM light-sheet microscope (LifeCanvas Technologies) at 1.8µm×1.8 µm×4µm voxel size (3.6× ∼.2NA objective). Stitched volumes (Imaris .ims format, generated by the SmartSPIM stitching pipeline) were annotated directly in SNT v5^4^.

#### Quantification of PSN*^Npy2r^* peripheral projection

PSN*^Npy2r^* terminals in the lung lobes were annotated manually. In the first analyzed left lung lobe, all terminals were marked, and tips within 125 µm (3D Euclidean distance) of a seed tip were then merged and replaced by their centroid, so that tufted terminals would not be overrepresented relative to simpler ones. The 125 µm cutoff was chosen from this lobe as approximately the third quartile of the nearest-neighbor distance distribution between tip locations (n = 2,825 tips; median = 91.9 µm; Q3 = 125.4 µm), computed with the Bookmark Manager in SNT. In subsequent lobes, this cutoff informed manual annotation, to avoid repeatedly marking tufted terminals, and no post hoc merging was applied.

#### Immunostaining on lung vibratome sections

Lungs were flushed with PBS via the pulmonary circulation, followed by perfusion through the right ventricle with 1 mL of prewarmed 6% gelatin (Sigma, G2500) in PBS. The lungs were then inflated through the trachea with 2% low-melting-point agarose in PBS and post-fixed as described above. Lung lobes (left and right cranial) were separated and glued onto the cutting stage of the vibratome, and sections (250 μm) were cut parallel to the ventral surface of the lobes. Vibratome sections were washed with PBS, blocked with PBS+0.5%Triton X-100+5% normal donkey serum for 1 hour at room temperature, then incubated with primary antibodies for 2.5 days at 4°C on a nutator/shaker as follows: Hamster anti-Platelet and Endothelial Cell Adhesion Molecule 1 (PECAM-1, Biorad MCA1370Z, 1:500); rat anti-Receptor for Advanced Glycation Endproducts (RAGE, Bio-techne MAB1179, 1:500); Goat anti-mCherry (SICGEN AB0040-200, 1: 800).

Antibody-stained sections were washed with PBS+0.5%Triton X-100 for 2 x 30 min, 2 x 1 hour, 1 x 2 hours, then incubated with secondary antibodies (1:500) for 1-2 days at 4°C on a nutator/shaker. Slices were cleared as above with the following modifications: fluorophores were cross-linked by in 4% PFA for 1h at 4°C and washed thoroughly with PBS. Slices were then incubated at 37°C with 50% CUBIC-L for 2h, then 100% CUBIC-L o/n with one reagent change. For refractive index matching, tissue was washed in PBS and incubated in 50:50 PBS:EasyIndex for 1h, followed by 12h–16h in 100% EasyIndex. Slices were mounted in Lab-Tek chambers and images were acquired on a Nikon spinning-disk confocal (Yokogawa CSU-W1 SoRa) with a 100x/1.45 NA oil objective at 0.0646×0.0646×0.2 µm/pixel, and deconvolved (Richardson-Lucy) using NIS-Elements.

#### Alkaline Phosphatase staining

Animals were perfused and inflated as described above. After removal from the body, the heart and inflated lungs were fixed with 4% PFA in PBS for 2 hours at 4°C. Both organs were then washed with PBS, incubated in PBS at 65–68°C for 3 hours to inactive endogenous alkaline phosphatase, and stained with BCIP/NBT solution (diluted in 0.1M Tris-HCl pH 9.6, 0.1M NaCl, 50mM MgCl2, 0.1% Triton X-100) overnight at room temperature. The next day, both organs were washed with PBS, post-fixed with 4% PFA in PBS overnight at 4°C, dehydrated with 50%, 75%, and 100% methanol, then cleared in BABB. Images were taken using a stereoscope.

### Cannula implantation

Animals were anesthetized with a mixture of ketamine (100 mg/kg), xylazine (10 mg/kg), and acepromazine (2 mg/kg) administered intraperitoneally and placed in a stereotaxic apparatus. Body temperature was maintained at 37 °C using a heating pad. Fiber-optic cannulas (Thorlabs, CFMLC15L05; 400 μm core diameter, NA = 0.5) were unilaterally implanted above the NTS. Stereotaxic coordinates relative to the occipital crest were as follows: anteroposterior (AP), +1.2 mm; mediolateral (ML), ±0.2 mm; dorsoventral (DV), −4.0 mm, with a 20° angle in the anteroposterior plane.

### Open field test

Animals were acclimated to the testing room in their home cages for at least 30 min before the experiment. Each animal was then gently placed in the center of an open-field arena (40 × 40 cm, 30-cm-high walls) and allowed to freely explore for 10 min. Behavior was recorded by an overhead camera.

For optogenetic stimulation during open field test, animals implanted with optic cannulas were connected to a LED light source (Prizmatix, Optogenetics-LED-Orange-Red) via optical patch cords and gently placed in the center of the open-field arena. During free exploration, Light pulses (625 nm, 10 Hz, 5 ms pulse width) were delivered for 10 s. Locomotor activity was recorded using an overhead camera.

### Whole-body plethysmography (WBP) recording

Whole-body plethysmography recordings were performed as previously described^5^. Animals were acclimated to the Vivoflow chambers (SciReq) for 2 h on the day prior to recording. On the recording day, animals were placed in the chamber for at least 2 h for data acquisition. Respiratory parameters were recorded and analyzed using IOX2 software (SciReq).

For optogenetic experiments combined with WBP recordings, the acclimation procedure was identical. Light stimulation was delivered when animals were in a quiet resting state with stable baseline breathing. Light pulses (625 nm, 10 Hz, 5 ms pulse width) were applied for 10 s.

### ECG telemetry recording

ECG was recorded wirelessly using an ETA-F10 transmitter (Data Sciences International, DSI). Transmitter implantation and electrode placement were performed according to the manufacturer’s surgical guidelines. Briefly, mice were anesthetized with isoflurane (3% for induction and 1–2% for maintenance) and positioned supine on a heating pad. The transmitter was implanted in a subcutaneous pocket along the lateral abdominal wall, and its two biopotential leads were tunneled subcutaneously toward the thoracic region. The positive lead was positioned beneath the caudal edge of the left ascending pectoral muscle, whereas the negative lead was placed between the muscle fibers of the transverse pectoral muscle. Both leads were secured to the surrounding musculature using nonabsorbable sutures to prevent displacement. The skin incisions were then closed with wound clips. ECG signals were acquired using Ponemah software (DSI) at a sampling rate of 1 kHz.

For ECG recordings during optogenetic stimulation in awake mice, animals were placed in their home cages positioned on a DSI telemetry receiver. Optogenetic stimulation was triggered by TTL signals generated by PowerLab system (ADInstruments). The same TTL signals were routed via a BNC cable to a DSI signal interface and recorded alongside the ECG signals to precisely mark light onset for subsequent data analysis.

For baseline heart rate measurements in DTA-ablated and control mice, animals were individually recorded in their home cages positioned on a DSI telemetry receiver. ECG signals were continuously recorded for 2 h, and the mean heart rate during the second hour was calculated and used as the basal heart rate for each mouse.

### Diaphragm EMG telemetry recording

The diaphragm EMG recording procedure was adapted from a previously published method with modifications^1^. Diaphragmatic EMG activity was recorded wirelessly using a DSI ETA-F10 transmitter connected to custom-made bipolar contact electrodes. The electrodes were constructed using two Teflon-coated stainless-steel wires (A-M Systems, 793200), each with a 1-mm exposed recording site. The two wires were loosely twisted together, with the exposed recording sites staggered approximately 2 mm apart. Each wire was soldered to one of the two biopotential leads of the ETA-F10 transmitter, and the solder joints were thoroughly insulated to prevent electrical short circuits. Mice were anesthetized with isoflurane (3% for induction and 1–2% for maintenance) and positioned supine on a heating pad. An abdominal incision was made to expose the abdominal surface of the diaphragm. A 21-gauge needle was inserted through the tissue at the right floating-rib region and left in place to guide the electrode wires. The loosely twisted electrode wires were threaded through the needle lumen, and the needle was then withdrawn. The same procedure was repeated at the sternum to guide the wires through, allowing them to extend across the abdominal surface of the diaphragm. The position and tension of the wires were carefully adjusted to ensure that both exposed recording sites maintained gentle contact with the diaphragm without penetrating the muscle or restricting its movement during respiration. Once properly positioned, the wires were secured at both the floating-rib end and the sternal end. The ETA-F10 transmitter was placed in the abdominal cavity, and its integrated suture rib was incorporated into the sutures used to close the abdominal wall, thereby securing the transmitter to the abdominal wall musculature. The skin was then closed with wound clips (9 mm AutoClips, Fine Science Tools, 12022-09).

Diaphragmatic EMG signals were acquired using Ponemah software at a sampling rate of 1 kHz and subsequently analyzed using custom Python scripts. In brief, raw EMG signals were high-pass filtered at 300 Hz. Integrated EMG was calculated by full-wave rectification followed by smoothing with a 50-ms moving-average window. Respiratory rate was determined by detecting peaks in the integrated EMG signal and expressed as breaths per minute. Mean integrated EMG amplitude and respiratory rate were calculated in 1-min bins. For each mouse, Mean integrated EMG amplitude was normalized to their respective mean baseline values during the 10 min immediately preceding treadmill running.

### Treadmill exercise test

Male mice were used for all treadmill experiments. Prior to the exercise test, mice were habituated to the treadmill for three consecutive days at speeds of 3, 6, and 9 m/min for 10 min per day, respectively, with a constant incline of 20°. On the test day, mice were subjected to treadmill running at a constant speed of 20 m/min and a 20° incline until exhaustion. A mild electrical stimulus (0.4 mA) was applied as needed to encourage running. Exhaustion was defined as remaining in continuous contact with the electrical grid for 5 s despite electrical stimulation. Total running time until exhaustion was recorded for each mouse.

For mice implanted with wireless EMG or ECG telemetry transmitters, the same treadmill habituation protocol was used. On the test day, mice were placed on the treadmill belt, and EMG or ECG recording was initiated while the belt remained stationary. After approximately 30 min of recording with the belt stationary, treadmill running was initiated using the exercise protocol described above.

#### Calculation of t_1/2_ of heart rate recovery

Heart rate (HR) was averaged in 1-min bins and aligned to running offset (time 0). Time points refer to bin centres (e.g., -0.5 min is the minute before running offset and 0.5 min is the first minute after offset). For each mouse, running HR was defined as the mean HR over the 5 min preceding running offset (−5 to 0 min), and final HR as the mean HR in the 9-10 min bin after offset. The 50% level was calculated as running HR − 0.5 × (running HR − final HR). The recovery half-time (*t_1/2_*) was defined as the first time after running offset at which HR fell to or below this 50% level, determined by linear interpolation between the centres of the two adjacent 1-min bins. If HR had already reached the 50% level in the first post-offset bin (0-1 min), *t_1/2_* was set to 0.5 min

### Bulk RNA sequencing and quantitative RT-PCR

Lung and heart tissues were collected one hour post running, and total RNA was extracted using the Direct-zol RNA Miniprep Kit (Zymo Research, R2053) according to the manufacturer’s instructions. Bulk RNA sequencing was performed by Plasmidsaurus with extracted RNA as starting material.

Quantitative reverse transcription PCR (RT-qPCR) reactions were performed using the Luna Universal One-Step RT-qPCR Kit (New England Biolabs, E3005S) on a QuantStudio 3 Real-Time PCR System (Thermo Fisher Scientific), with 20 ng of total RNA used as input per reaction. Each sample was analyzed in technical duplicate for each gene, and the mean Ct value of the two technical replicates was used for subsequent analysis. Relative gene expression levels were calculated using the 2^−ΔΔCt^ method, with *Actb* as the internal reference gene. Gene-specific primers were designed using NCBI Primer-BLAST (https://www.ncbi.nlm.nih.gov/tools/primer-blast/) to minimize potential off-target amplification. The following primer sequences were used: *Actb*: forward, 5′-GATTACTGCTCTGGCTCCTAG-3′; reverse, 5′-GACTCATCGTACTCCTGCTTG-3′. *Hspa1a*: forward, 5′-TGGCCTTGAGGACTGTCATT-3′; reverse, 5′-AGCCCACGTGCAATACACAA-3′. *Hspa1b*: forward, 5′-TGTTCCAGTAGCCTGGGAAG-3′; reverse, 5′-ACAGTGCCAAGACGTTTGTT-3′.

### Statistical Analysis

The sample sizes for each experiment are indicated in the corresponding figures or figure legends. Statistical analyses and data visualization were performed using GraphPad Prism (v11.0). Data are presented as mean ± s.e.m. Statistical tests used for each comparison are specified in the figure legends. Statistical significance is indicated by asterisks as follows: *P < 0.05; **P < 0.01; ***P < 0.001; ****P < 0.0001.

## Notes

### Competing Interest Statement

The authors have declared no competing interest.

